# Multiscale chromatin remodeling and structural protein redistribution during viral infection reshape genome structure–function relationships

**DOI:** 10.64898/2026.12.28.777168

**Authors:** Cullen Roth, Eric M. Small, Vrinda Venu, Samantha H. Adikari, Shounak Banerjee, Roxana B. Bujack, Sasha Bacot, Shawn R. Starkenburg, Christina R. Steadman

**Affiliations:** Genomics & Bioanalytics Group, Los Alamos National Laboratory, Los Alamos, NM, USA; Biochemistry & Biotechnology Group, Los Alamos National Laboratory, Los Alamos, NM, USA; Information Sciences Group, Los Alamos National Laboratory, Los Alamos NM, USA

## Abstract

Viral infection induces extensive transcriptional reprogramming of host cells, yet the accompanying changes in three-dimensional genome organization and their relationships to gene regulation remain poorly understood. Here, we integrate Hi-C, CUT&Tag profiling of CTCF, RAD21, and LMNB1, RNA-seq, and 3D genome modeling to delineate host genome structure-function relationships during human coronavirus 229E infection. We observe progressive, multiscale chromatin reorganization particularly during late-stage infection. Chromatin contacts shift from shorter (10 kb–1 Mb) toward longer genomic distances (>25 Mb), accompanied by increased inter-chromosomal interactions (8.2% to 27.6%) and extensive A/B compartment switching. Although ∼1% of chromatin loops are significantly remodeled, these loops preferentially associate with persistent differential gene expression. Structural proteins undergo widespread redistribution, with occupancy gains enriched at transcription start sites and protein-specific associations with loop strength and compartment identity. Transcriptional reprogramming affects nearly half of expressed genes, exhibiting nuanced, temporally dependent associations across genomic scales, protein identities, and stages of infection. Our findings demonstrate that coronavirus infection preferentially remodels higher-order chromatin architecture while selectively perturbing established genome structure–function relationships, highlighting genome organization as an important regulatory interface between viral infection and host transcriptional responses.

## Introduction

The three-dimensional organization of the genome is a critical determinant of gene regulation and cellular function. Within the nucleus, chromosomes occupy distinct spatial territories and fold into a hierarchical architecture comprising compartments, topologically associating domains (TADs), and chromatin loops [^1–4^]. This structural organization is not incidental: structural and polymer-based models demonstrate that the physical properties and conformations of chromatin fibers can shape long-range regulatory contacts and gene activity [^5^]. Examples of this intentional structural organization include chromatin looping, which enables distal regulatory elements such as enhancers to physically contact gene promoters, bringing transcriptional machinery into spatial proximity with target loci [^6^]. These contacts are stabilized and organized by a set of structural proteins, most notably CTCF, which demarcates domain boundaries. Additionally, the cohesin complex, which extrudes chromatin into loops, works in concert with CTCF and nuclear lamina components to tether chromatin to the nuclear periphery and enforce spatial segregation of active versus inactive genomic regions. The resulting genomic spatial configuration is deeply integrated with transcriptional output. Hi-C and related proximity ligation sequencing technologies capture physical interactions between distinct sections of DNA, genome-wide at increasing resolution, revealing that chromatin architecture is not static but highly dynamic, reorganizing in response to developmental cues, the cell cycle, and cellular stress, among other perturbations [^7–9^]. Yet the mechanistic underpinnings of how architectural changes drive, rather than merely reflect, changes in gene expression remain incompletely understood. Further, the tools available to move beyond two-dimensional contact maps toward interpretable three-dimensional models and visualizations of chromosomal structure remain a significant bottleneck in the field [^10^].

The genome does not exist in isolation from the broader cellular environment, and accumulating evidence suggests that pathogen exposure represents a potent perturbation of chromatin architecture. Cells respond to infection through cascades of intracellular signaling that alter transcription factor activity, chromatin remodeling, and nuclear organization; yet, the genome itself may be considered an active participant in these responses, rather than a passive substrate [^11^]. It is well established that viruses modulate host gene expression to suppress immune defenses, co-opt cellular biosynthetic machinery, and establish conditions permissive for replication [^12,13^]. However, the mechanisms by which this transcriptional reprogramming is achieved remain largely underexplored, particularly at the level of three-dimensional genome organization. In the context of virology, the past several years of research have generated an extraordinarily rich literature on the molecular and clinical consequences of SARS-CoV2 infection, including detailed characterization of viral entry, replication, host immune evasion, and the transcriptional signatures associated with disease severity [^11,14^]. Although an expanding body of research has documented coronavirus-induced epigenetic regulation [^15–20^], comparatively few studies have directly examined how infection remodels host three-dimensional genome architecture, how these architectural changes intersect with epigenetic programs, and how their coordinated disruption influences transcriptional responses [^11,21^]. This gap is not without consequences: if the spatial organization of the genome encodes regulatory information that precedes and shapes the transcriptional response to infection, then the chromatin architecture of a host cell may harbor predictive information about the trajectory of infection and its downstream pathological consequences, information that may be missed in transcript-level analyses alone.

We reason that viral infection, as an acute and potent environmental perturbation, provides an informative model system for dissecting the relationship between genome architecture and gene regulation at scale. Human coronavirus 229E (HCoV-229E) was selected as a model pathogen given the depth of available molecular and phenotypic characterization[^13^], enabling integration of chromatin architectural findings with a well-annotated functional landscape. We hypothesized that infection would induce measurable, genome-wide reorganization of chromatin contacts and that these architectural changes would be reflected in the redistribution of key structural proteins. These include CTCF and cohesin structures, containing the protein RAD21, which organize loop domains, and LaminB1 (LMNB1), which contributes to tethering lamina-associated chromatin at the nuclear periphery [^22–25^]. We presume that changes in chromatin looping at a local scale would be mechanistically associated with differential gene expression. Given that the range of chromatin compartment reorganization observed during major cellular transitions such as differentiation spans roughly 25-30% of compartments [^26,27^], we anticipated that viral perturbation may drive more focal, sub-threshold changes that nonetheless carry substantial regulatory consequences. We also expect that the architectural response would be temporally structured, with early and late phases of infection producing distinct chromatin states that might reveal the sequential nature of the host-pathogen interface and, potentially, windows for therapeutic intervention.

To test these hypotheses, in our model HCoV-229E infection of MRC5 cells, we performed time-course Hi-C analyses alongside CUT&Tag profiling, assaying the occupancy of the structural proteins CTCF, RAD21, and LMNB1, paired to transcriptomics (via RNA-seq). We generated multi-omic, genome-wide datasets resolved at 24 and 48 hours post infection (HPI). Each of these profiles were processed using our multi-omics pipeline SLUR(M)-py [^28^], and here, we developed genome-wide tests to 1) identify genomic regions displaying dynamic behavior post 229E infection, 2) associate changes in chromatin structures with alterations to structural protein occupancy, and 3) understand how these changes relate to gene expression. Three-dimensional modeling [^10,29^] was used to demonstrate changes in chromatin compartments and organization, with visualization of chromatin compaction post infection. The results of differential analyses across data domains were also combined, and we developed appropriate null models of independence to test for coordinate changes in temporal patterns of dynamically expressed genes, protein binding sites, and linked chromatin contacts changes.

Integrated multi-omics show that HCoV-229E infection drives progressive, genome-wide reorganization of chromatin architecture that is mechanistically coupled to changes in occupancy and distribution of structural proteins, as well as alterations in gene expression. Chromosomes exhibit significant contact remodeling at large domains representing TADs and reorganization of chromatin compartments as infection progresses. At more local scales, infection induces the formation and redistribution of a discrete set of chromatin loops (at sub-50 kb resolution), representing a distinctive architectural signature of infection. This looping reorganization is accompanied by coordinated redistribution of cohesin structures (which include the protein RAD21) and CTCF, which function as loop anchors at TAD boundaries, though cohesin is capable of independently anchoring loops during infection. The redistribution of LMNB1 further reflects large-scale changes in nuclear peripheral organization coincident with these local events and changes in gene expression. Critically, differentially expressed genes are significantly enriched within newly formed or restructured loops, establishing a direct spatial link between architectural remodeling and transcriptional output. These findings demonstrate that genome structure provides a regulatory layer that responds to functional change during infection, and that the host chromatin landscape encodes mechanistic information about the progression of viral pathogenesis that is not accessible from gene expression data alone.

## Results

### HCoV-229E infection induces reproducible, genome-wide remodeling of chromatin

To define the impact of 229E infection on higher-order chromatin organization, we performed Hi-C sequencing on bulk cell populations of the MRC-5 cell line collected at 24 and 48 hours post infection (HPI), alongside matched control samples (mock infection) in biological replicates (Figure 1A, Sup. Figure 1A). From these experiments, chromatin contacts, along with CUT&Tag assays of structural proteins, and transcriptomics were collected (Figure 1B). Across all conditions, Hi-C libraries exhibited high mapping quality with over 560 million valid Hi-C contacts post processing (Sup. Figure 1A, 1B), robust intra-chromosomal contact enrichment (>0.80 on average, Sup. Figure 1C), and strong concordance between biological replicates (Sup. Figure 1D - with Spector reproducibility [^30^] scores >0.80 between replicates). Furthermore, principal component analysis (PCA) of Hi-C contact counts (at 100 kb, Figure 1C), transcriptomic profiles of expressed genes (RNA-seq, Figure 1D), and profiles from CUT&Tag assays (Figure 1E), show distinctive separation of mock and 229E infected samples across all sequencing assays.

**Figure 1:**
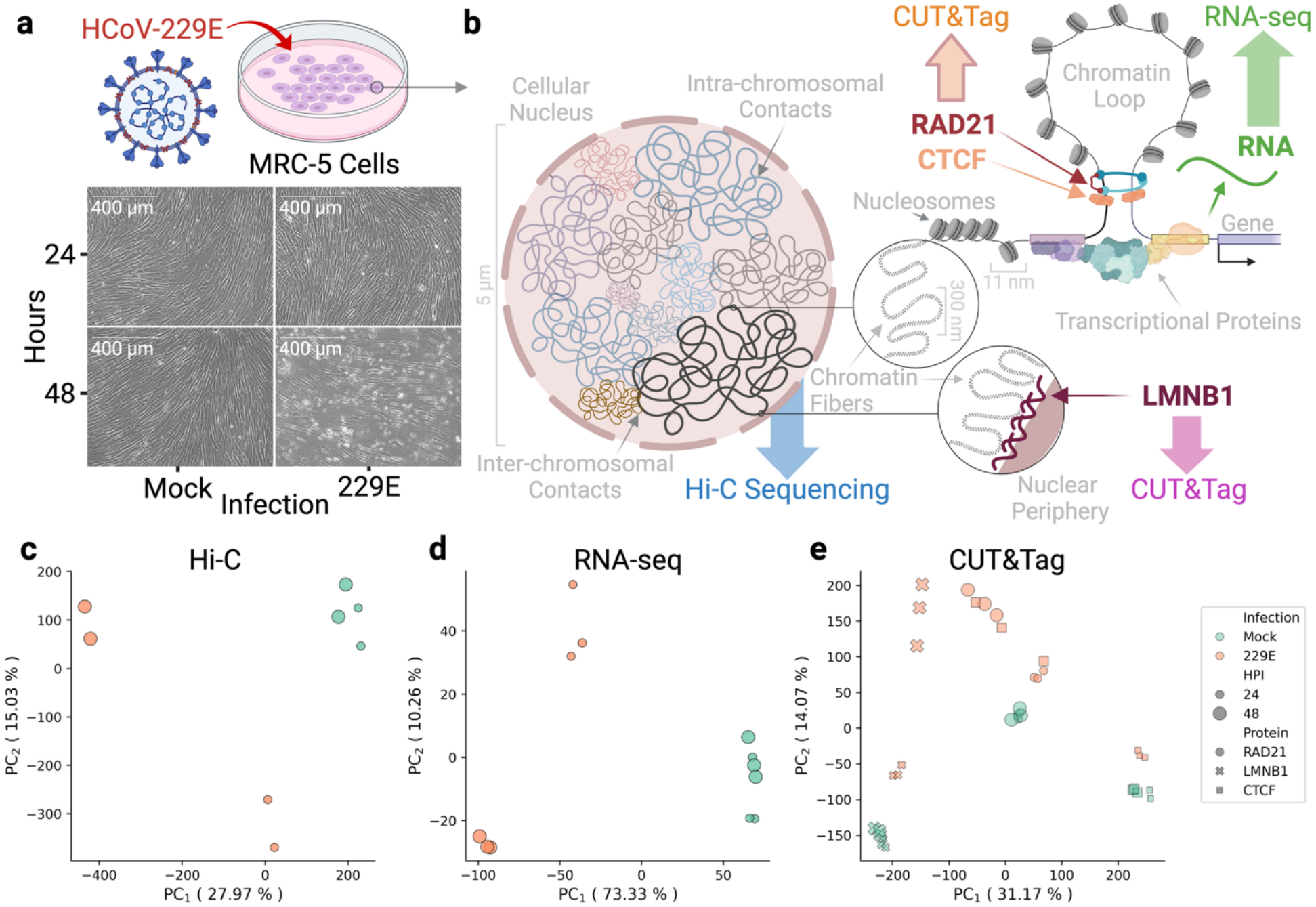
MRC-5 experimental design and data collection. **a)** From populations of MRC-5 cells infected with HCoV-229E, 3D chromatin architecture, chromatin structural proteins, and transcriptomics were assayed using Hi-C, CUT&Tag, RNA-seq, (respectively) at 24 and 48 hours post infection (HPI) to monitor the changes in **b)** 3D genomic organization, transcriptional loops, protein abundance and occupancy, and gene transcription. **c)** Principal component analysis (PCA) of chromatin conformation contacts counted every 100 kb between mock and 229E infected samples (blue and tan colors respectively) at 24 and 48 hours post infection (HPI, x’s and o’s respectively). **d)** PCA of gene transcription counts form RNA-seq experiments similarly for mock and 229E infected samples at 24 and 48 HPI (as in c). **e**) Multi-omic PCA of CUT&Tag assays for CTCF, RAD21, and LMNB1 (squares, circles, and x’s, respectively) from mock and 229E infected samples (blue and tan colors, respectively) at 24 and 48 HPI (size of markers denotes the time-point).

Our examination of changes in chromatin conformational start at the level of chromosomes. At these resolutions, Hi-C contact matrices show alterations in DNA interaction frequencies following infection and chromosome-scale reorganization, with distinct changes emerging at 24 HPI (Figure 2A, B) that become more pronounced by 48 HPI (Figure 2C, D). Maps of chromatin contact fold-change (log_2_ scale) calculated from Hi-C maps at 24 and 48 HPI further reveal large alterations in chromatin contacts, predominantly between large distal regions (Figure 2C, D). Similar patterns are evident in down-sampled Hi-C maps along other chromosomes (Sup. Figure 2) and visually consistent across Hi-C replicates (Figure 2A, C; Sup. Figure 2).

**Figure 2:**
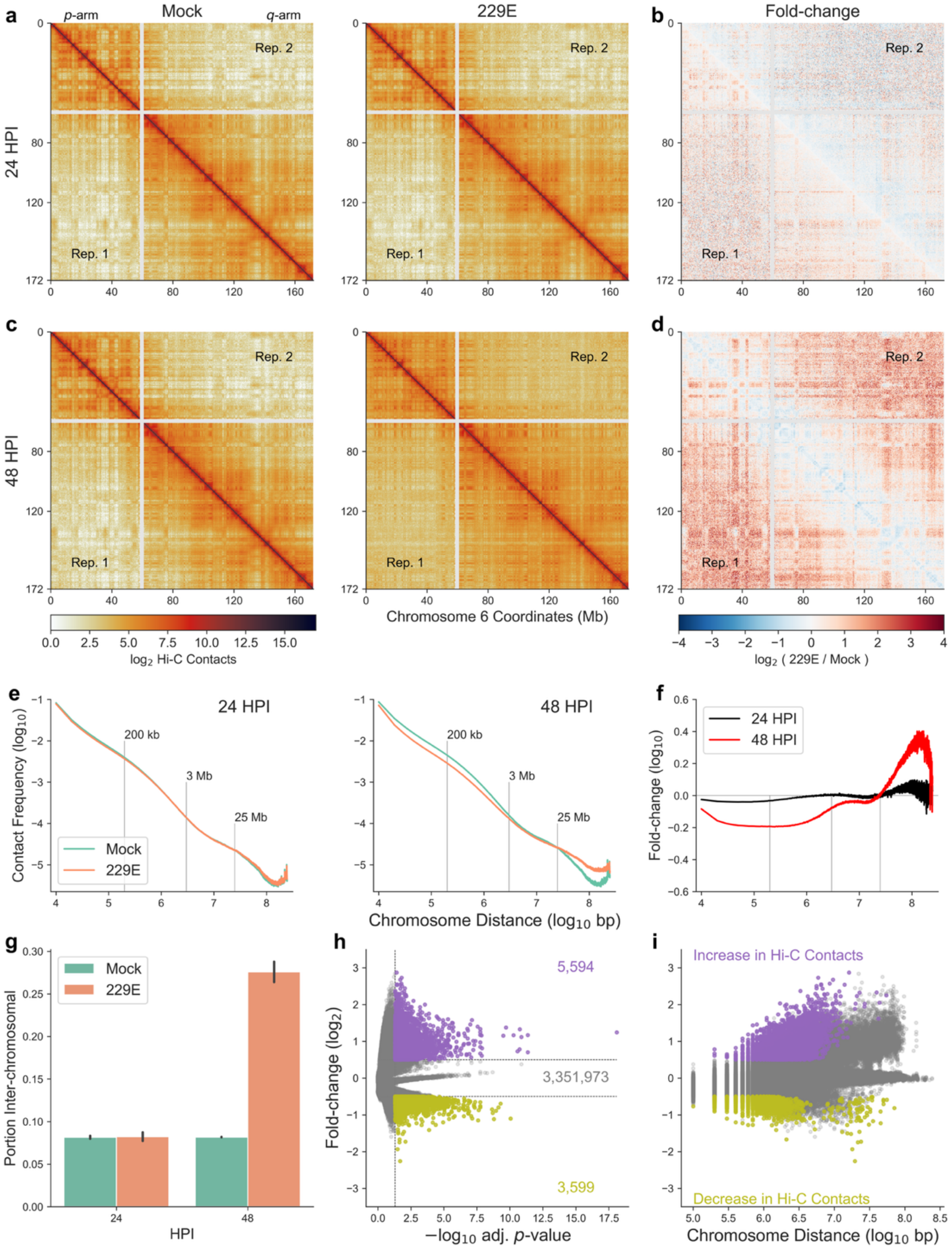
Chromatin conformation dynamics across 229E infection. **a**) Hi-C maps of chromosome 6 (x- and y-axis) in mock and 229E infected samples (first and second, columns respectively) at 24 HPI and **c**) 48 HPI. Hi-C maps from two individual replicates are displayed on the upper and lower diagonals of each square. Darker orange colors indicate stronger interactions along chromatin in 3D space. **b)** The fold change (log2) at a 250 kb resolution between mock and 229E infected Hi-C maps of chromosome 6 are shown in the third column of A at 24 HPI and **d)** 48 HPI. For visualization, all Hi-C maps (across replicates and the infection time course) were subsampled to 504.7 million intra-chromosomal contacts. **e**) Average distance decay profiles showing the contact frequency (y-axis, log_10_ scale) as a function of genomic distance (x-axis, log_10_ scale) at 24 and 48 HPI (first and second rows, respectively). Teal and orange colors depict distance decay curves from mock and 229E infected replicates, respectively. **f)** The fold-change (y-axis, log_10_) in the distance decay between paired 229E and mock infected replicates as a function of genomic distance (x-axis) at 24 and 48 HPI (black and red colors, respectively). **g**) Differential analysis of Hi-C contacts: the portion of contacts between chromosomes (inter-chromosomal, y-axis) across replicates from mock and 229E infected samples (x-axis). Hi-C contacts were counted, for distance based, parametric modeling every 100 kb (both within and between chromosomes) and passed into differential analysis. **h)** A volcano plot depicting the fold-change (y-axis) of genomic contact counts against and the -log_10_ of the adjusted p-value (x-axis). With an adjusted p-value threshold of 0.05 and minimum, absolute fold-change greater than 0.5, 5,595 and 3,599 genomic bin pairs show significantly differential interactions (purple and olive colors, respectively). **i)** The fold change in genomic contact counts (y-axis) as a function of chromosome distances (x-axis, log_10_). Purple and olive colors show paired chromatin regions from differential analysis with significant decreases or increases in Hi-C contacts post infection (respectively). The average difference in genomic distance between purple and olive distributions is 1.3 Mb and significantly larger than zero (p-value < 0.001, permutation test of mean difference, n = 1000).

To further quantify global changes in chromatin architecture, we calculated genome-wide distance-decay profiles across samples at 24 and 48 HPI (Figure 2E). At 24 HPI, the average distance-decay profiles of HCoV-229E-infected cells closely resembled those of mock controls, with minimal differences in contact frequencies across genomic distances. However, by 48 HPI, infected cells exhibited substantial changes in contact probabilities, characterized by decreased contact frequencies between approximately 10 kb and 1 Mb and increased interactions between genomic regions separated by more than 25 Mb. These changes were accompanied by a pronounced increase in the proportion of inter-chromosomal contacts, which remained near 10% in both mock and infected samples at 24 HPI. By 48 HPI, the proportion of inter-chromosomal contacts increased from 8.2% in mock controls to 27.6% in HCoV-229E-infected cells, representing a 3.4-fold increase (Figure 2G). Together, these findings indicate substantial reorganization of chromatin architecture during the later stages of infection, characterized by a shift toward longer-range genomic interactions and increased contacts between chromosomes. These patterns were consistent across biological replicates (Sup. Figure 3), while chromosome-specific distance-decay profiles closely mirrored genome-wide trends at both time points (Sup. Figure 4 and Sup. Figure 5), suggesting a broadly distributed architectural response to infection across chromosomes.

**Figure 3:**
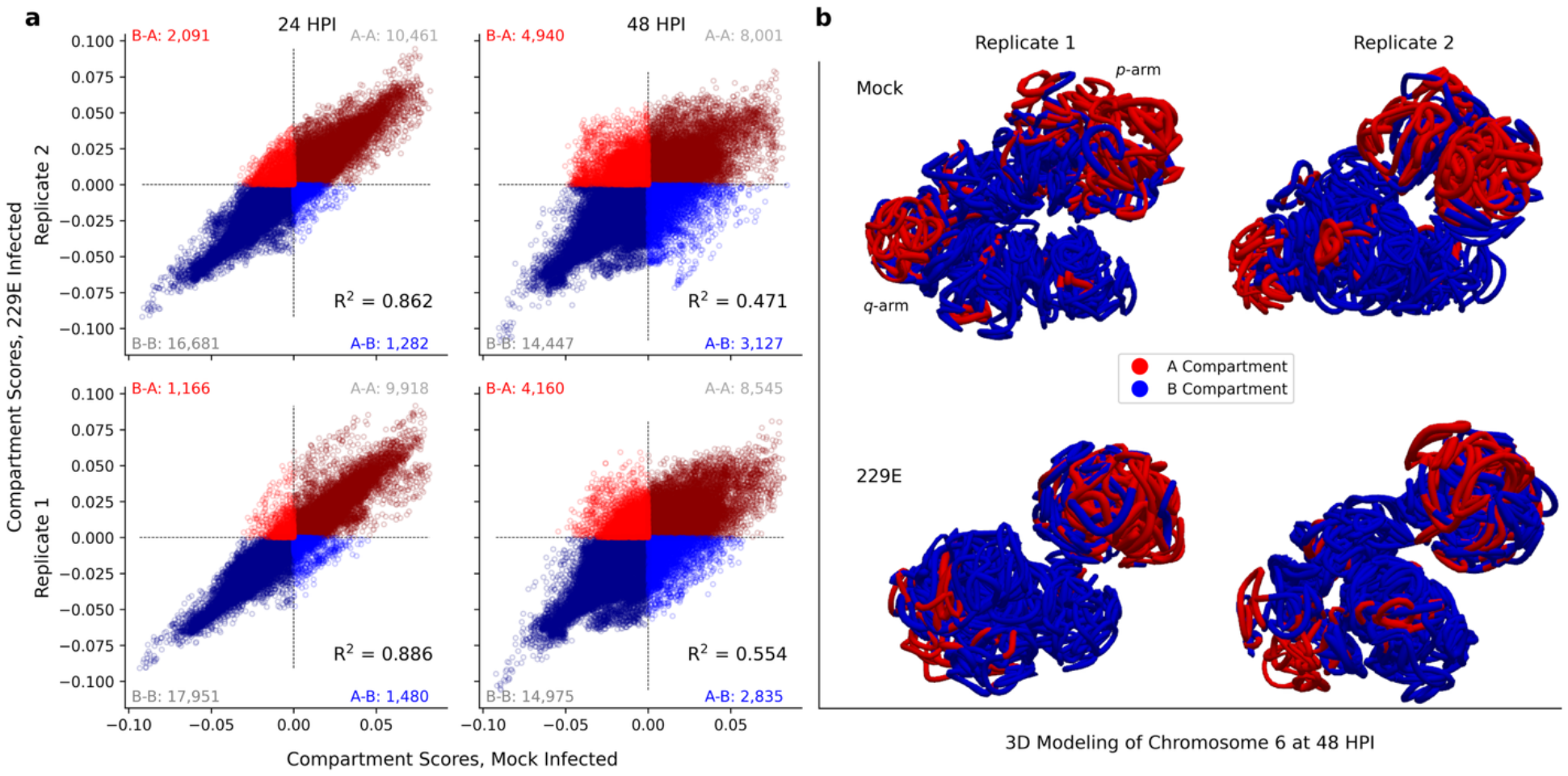
Changes in chromatin compartment scores. **a**) The x-axis represents corrected, scaled compartment scores across chromosomes from mock control samples while the y-axis depicts the same scores from paired 229E infected, Hi-C samples. Rows separate replicate pairs while columns left to right show regression of 229E infected compartment scores versus mock controls at 24 and 48 HPI (left to right, respectively). The number of compartment shifts are annotated within each quadrant, separated by colors with blue indicating a shift from the A to B while red dots show compartment shifts from B to A. The *R*^2^ values are also shown highlighting the change in variance explained in y by x. **b**) Models of chromosome 6 made from Hi-C maps of Mock and 229E infected samples (top and bottom, respectively) at 48 HPI across replicates (left and right respectively). The skinny and larger tubes show 100 kb regions with significant decreases or increases (respectively) in chromatin contact counts post infection while red and blue color denote average chromatin compartment assignments (A, open and B, closed, respectively) from mock samples at 48 HPI; these scores are painted on all four models to show changes in structure to compartment relationships relative to mock controls across replicates.

**Figure 4:**
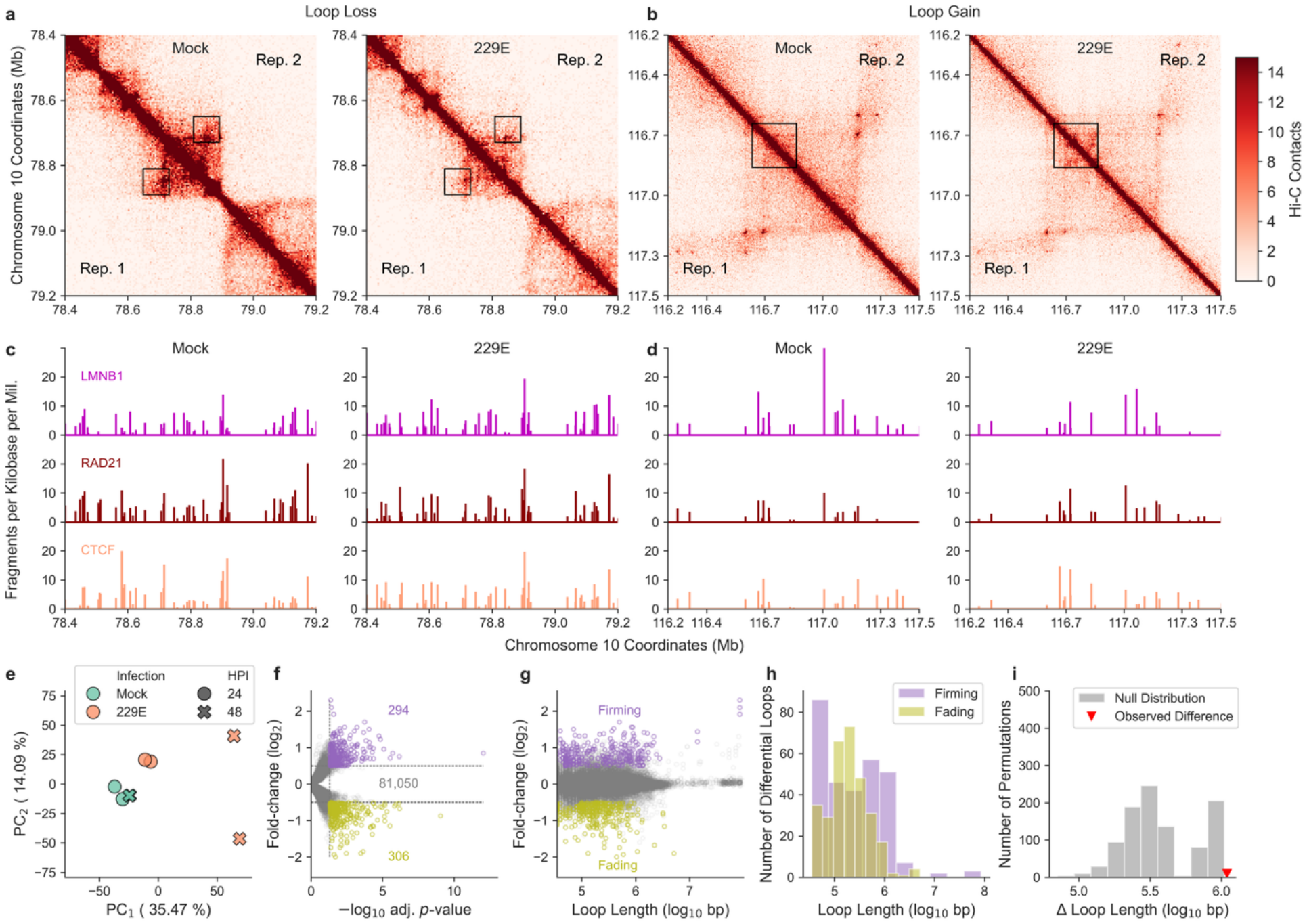
Chromatin loop dynamics post viral challenge. **a–b**) Representative chromosome 10 Hi-C maps showing loop loss and loop gain (black boxes, **a** and **b**, respectively) across mock and HCoV-229E–infected replicates (Hi-C maps, left to right respectively). Replicates are separated along the diagonal; white-to-red intensity denotes increasing contact frequency. **c–d**) CUT&Tag profiles of LMNB1, RAD21, and CTCF across the loop regions shown above in **a** and **b**, respectively, for mock and infected samples. **e**) PCA of contacts within called loops; teal and orange indicate mock and infected samples, while circles and crosses denote samples from 24 and 48 HPI. **f**) Differential loop-contact analysis. The x-axis shows statistical significance and the y-axis shows log2 fold change (infected/mock); purple and olive indicate significantly strengthened and weakened loops, respectively (adjusted *p*-value < 0.05; |log2 fold change| > 0.5). g) Loop-contact log2 fold change by linear loop length. **h**) Distributions of loop lengths for strengthened and weakened loops. **i**) Difference in mean loop length between strengthened and weakened loops. Gray bars show the null distribution; the red triangle marks the observed difference (10^6^ bp; *p*-value < 0.001).

**Figure 5:**
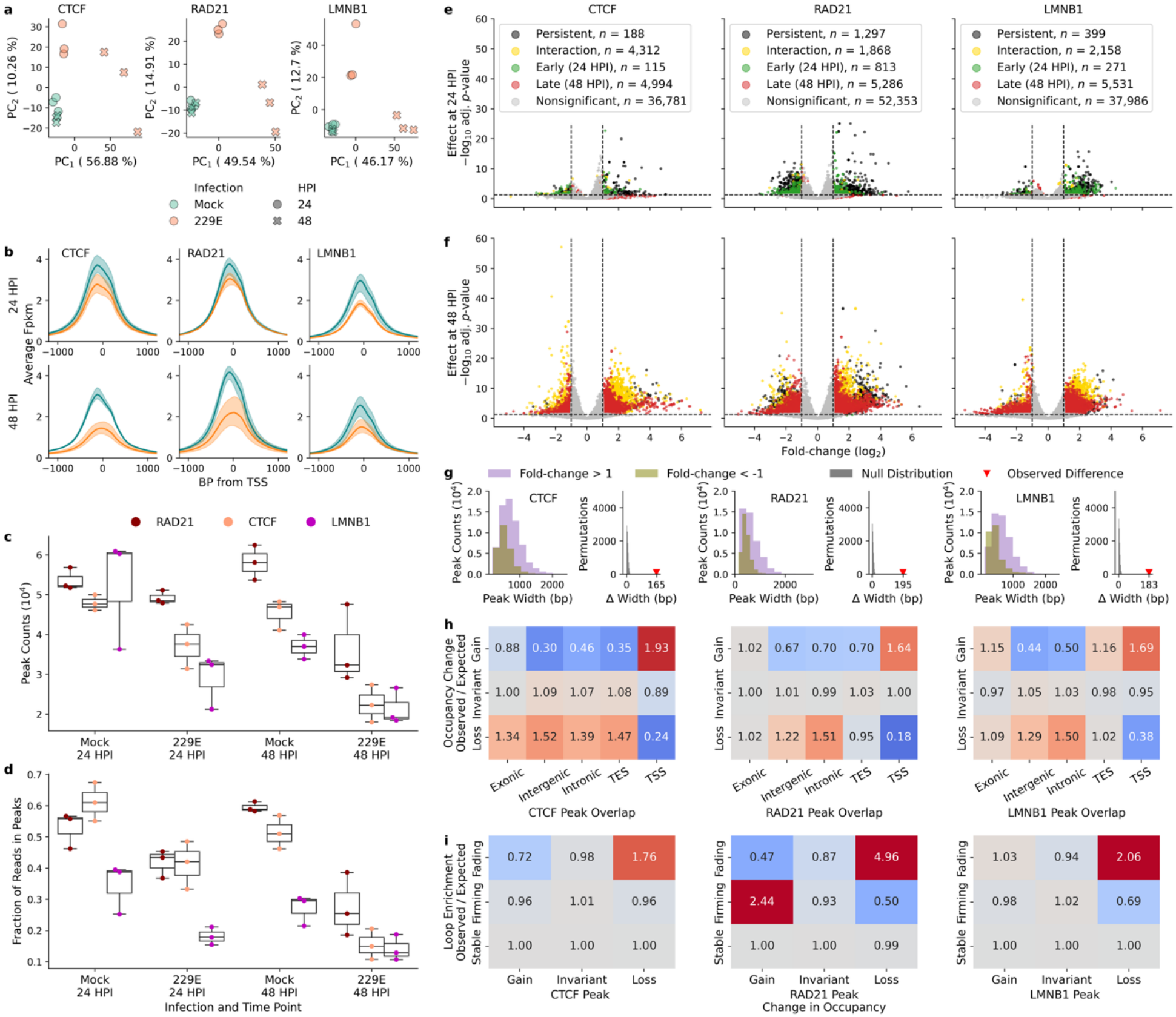
Temporal differential analysis of peak occupancy counts for CTCF, RAD21, and LMNB1. **a**) PCA of CTCF, RAD21, and LMNB1 fragment profiles, left to right respectively. Teal and orange colors separate mock and 229E infected samples while o’s and x’s denote samples collected at 24 and 48 HPI (respectively). **b**) The average fragments per kilobase per million (Fpkm, y-axis) centered on TSS for CTCF, RAD21, and LMNB1 (left to right, respectively) at 24 and 48 HPI (top and bottom rows respectively). Teal and orange lines depict the mean Fpkm profile 1000 bp up- and downstream of the TSS (x-axis), shaded regions show the minim and maximum values across replicates. **c**) Called peak counts across CUT&Tag assays of RAD21, CTCF, and LMNB1 (brown, salmon, and magenta, respectively) across the infection time-course from mock and 299E infected samples (x-axis). Boxplots show the median peak counts and inter quartile range across replicates. **d**) Fraction of reads in called peaks (y-axis) across assays of RAD21, CTCF, and LMNB1 (as in C). **e**) Volcano plots showing the effect and change in occupancy at 24 HPI, estimated from differential analysis of fragment counts within CTCF, RAD21, and LMNB1 peaks (left to right, respectively); colors depict peaks with effects that are persistent (significant change at both 24 and 48 HPI, black points), have a significant interaction across time (yellow), an effect only at 24 HPI (early, green points), and later at 48 HPI (late, red dots). Grey points show peaks with no significant change in occupancy post infection. **f**) Results from differential analysis (as in E) but displaying the estimated change in occupancy/effect at 48 HPI. In E and F black and dashed lines show detection threshold in fold-change (vertical lines) and significance (horizontal). **g**) Distributions of peak widths (x-axis) between peaks increasing (purple, fold-change > 1) and decreasing (olive, fold-change < -1) in occupancy post infection for CTCF, RAD21, and LMNB1 (left to right, respectively). Grey distributions show null distributions of differences in peak width (x-axis) between peaks increasing and decreasing in occupancy; red arrows note the observed difference in average peak widths between groups. **h**) Enrichment analysis of differential peaks (y-axis) and their association with annotated genomic features (x-axis) for CTCF, RAD21 and LMNB1 (left to right, respectively); Peaks gaining in occupancy are significantly associated with TSS across all three proteins. **i**) Enrichment analysis between differential occupancy in CTCF, RAD21, and LMNB1 peaks (x-axis, left to right respectively) with differential chromatin loops (y-axis). Peaks losing occupancy are associated with fading chromatin loops in all three proteins. RAD21 peaks gaining in occupancy as strongly associated with firming loops, showing an enrichment greater than two-fold.

### Infection increases chromatin interactions across large genomic distances (> 2 Mb)

To assess infection-associated changes in mesoscale chromatin organization, we quantified genome-wide contacts in 100 kb bins. This resolution captures TAD-scale and finer subdomain structure while retaining sufficient counts for robust statistical modeling [^2,3^]. Contacts were represented as 100 kb × 100 kb matrix and analyzed using distance-based parametric count modeling. There are 9,193 differentially interacting regions across the genome in response to infection. Of these chromatin regions, 5,594 are significantly increasing in contact frequency while 3,599 are decreasing in contact post infection (Figure 2H, absolute fold-change > 0.5, and adjusted *p*-value < 0.05, differential analysis from parametric count modeling). Regions exhibiting increased chromatin contact frequencies are separated by a median genomic distance of 2.1 Mb, compared with 600 kb for regions exhibiting decreased contact frequencies. The median difference in these linear genomic distances (∼1.5 Mb) is significant (Figure 2I, *p*-value < 0.0001, 10,000 permutations of median distance). This finding is consistent with results from distance-decay profiles showing a loss of contacts in regions between 10 kb – 1 Mb and an increase in chromatin contacts in distally related regions. This modest number of differentially interacting regions is consistent with biologically meaningful genome-wide remodeling and not architectural collapse or statistical noise.

### A quarter of chromatin compartments shift identify during late-stage infection

In parallel with TAD-level chromatin organization, we examined the dynamics of A/B chromatin compartments across the genome. A and B compartments broadly reflect transcriptionally active and inactive chromatin environments. Compartment assignments were inferred from eigenvector decomposition of chromosome-specific Pearson correlation matrices derived from Hi-C contact maps. Orientation of the eigenvector can vary across chromosomes and samples; therefore, these values were oriented using multiple orthogonal biological datasets, including RNA-seq, RAD21 occupancy, and GC content (see Methods). Across the HCoV-229E infection time course, the first principal component was frequently correlated with chromosome position rather than orthogonal biological datasets, suggesting that it captured the chromosome arm organization rather than the A/B compartmentalization (Figure 3). For most chromosomes in this dataset, the second or third principal component showed greater concordance with orthogonal biological data and was therefore selected to represented compartment organization and assignment. Following eigenvector selection, orientation, and quantile normalization across all samples (to provide similar scaling across sample), we identified 30,515 chromatin compartments at a resolution of 100 kb. Each 100 kb region with an eigenvalue greater than zero is assigned to the A chromatin compartment or labeled as B otherwise.

At 24 HPI, the chromatin compartment assignments remain relatively stable following infection. On average (across replicates) roughly 5.3% of compartments opened from B compartments to active A states post 229E challenge. Conversely, an average of 4.5% of chromatin compartments that started as active, closed into B compartments at 24 HPI. In contrast, a greater redistribution in compartment states occurred at 48 HPI, with nearly 15% of regions assigned to the B compartment in mock controls switching to A within infected samples. Additionally, nearly 10% of compartments shifted from active A compartments to closed B compartments after 48 HPI. Consistent with these observations, compartment scores strongly correlated between mock and infected samples at 24 HPI (mean *R*^2^ = 0.874 across replicates), and substantially less correlated at 48 HPI (mean *R*^2^ =0.513 across replicates; Figure 3A). Together, these results demonstrate that compartment assignment organization is relatively stable early in infection but diverges substantially as infection progresses.

To visualize the changes in the context of higher-order chromosome organization, we performed 3D chromosome modeling at 48 HPI of chromosome 6, which revealed pronounced changes in spatial organization following infection (Figure 3B). In mock control samples, regions assigned to the A compartment clustered within both the p- and q-arms and showed similar organization across biological replicates. Following infection, these regions become compact and their proximity in 3D space is reorganized (Figure 3B). A prominent node of active A-compartment chromatin within the q-arm of the chromosome was consistently organized across mock control samples but becomes dispersed at 48 HPI. This observation of compaction is constant with differential Hi-C interaction analyses, which identified increased contacts between linearly distal genomic regions. Visualization of these interactions in 3D space clearly shows how distal chromatin regions belonging to the same chromatin compartment interact and then shift in organization post infection. Overall, we observe a progressive reorganization of higher-order chromatin structure during HCoV-229E infection, characterized by a redistribution of A/B compartment organization, including altered spatial interactions among distal regions resulting in compaction.

### Infection selectively strengths chromatin loops, spanning large genomic distances

To examine infection-induced changes at finer genomic resolutions, we assessed chromatin loops across mock and HCoV-229E infected samples. Analysis at this scale provides greater insight into the potential functional consequence of altered chromatin organization by resulting interactions between specific genomic regions. Loops were identified at genomic resolutions of 5, 10, and 25 kb and merged across Hi-C maps, generating 86,334 unique chromatin loops. Hi-C contacts between loop anchors were quantified across samples to identify loops that gained or lost contact strength following infection. Contact frequency decreases as genomic distance increases between interaction regions; therefore, differential analysis accounted for both sequencing depth and linear genomic distance separating loop anchors to control for larger loops having potentially fewer Hi-C contacts due to greater separation in genomic distance. PCA of Hi-C contacts within loops separates mock and 229E infected samples, with greater variability among infected samples at 48 HPI (Figure 4E). Consistent with this observation, the relationship between genomic distance and Hi-C contact frequency was most impacted at 48 HPI. Across all samples, genomic distance-based models explained a median of 32.1% of the variation in the expected Hi-C contacts, compared with an average of 14.5% in infected samples at 48 HPI (Sup. Figure 6). This reduction in variation suggests that the expected relationship between genomic distance and contact frequency becomes less predictive as infection progresses, consistent with the boarder changes in genomic organization observed at 48 HPI.

**Figure 6:**
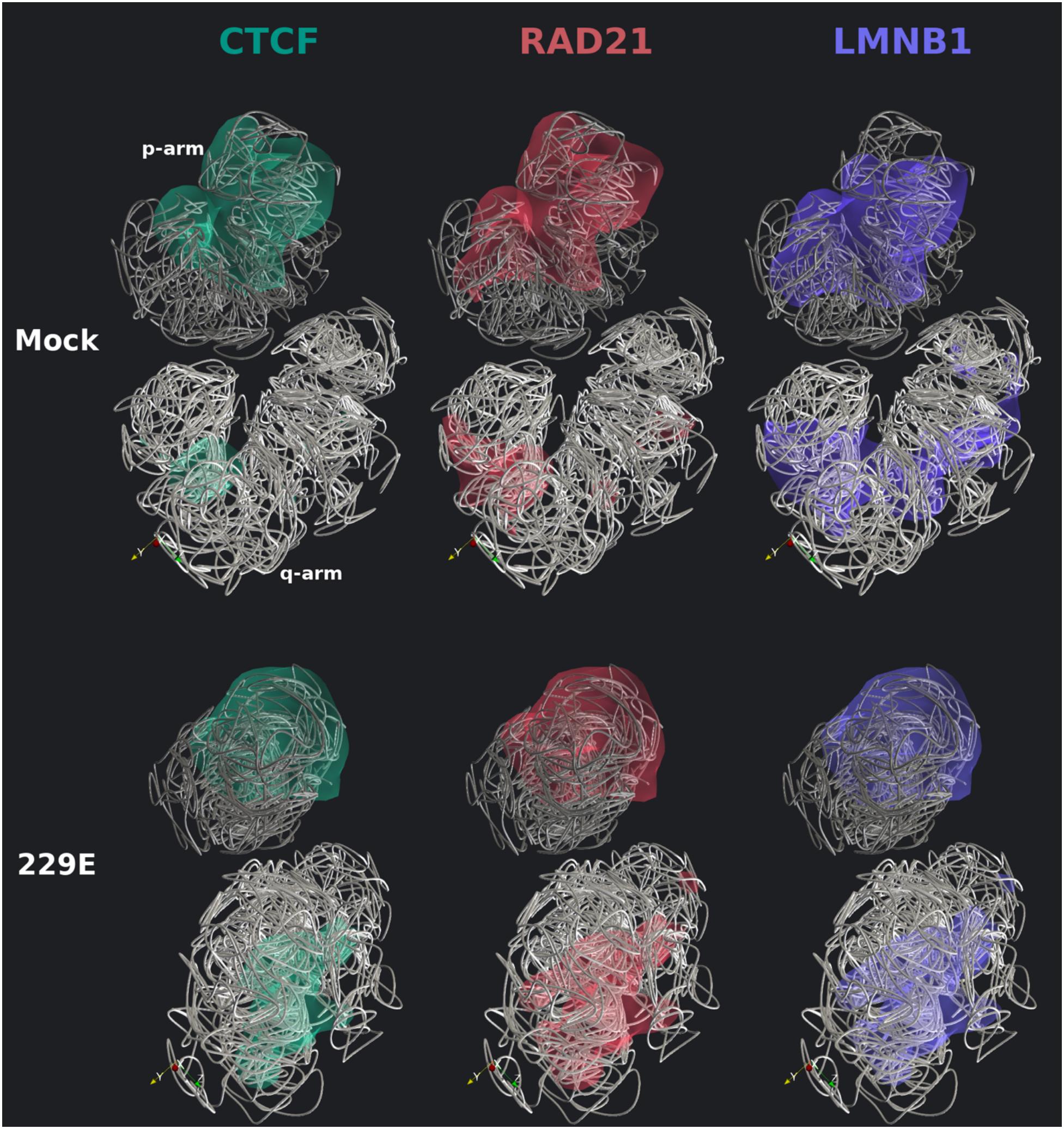
Three-dimensional visualization of chromosome 6 and protein-associated signal at 48 HPI. Reconstructed chromosome 6 structures derived from Hi-C data are shown for mock-infected (top row) and HCoV-229E–infected MRC-5 cells (bottom row) at 48 HPI. The columns/colored clouds display volumetric CUT&Tag signal for CTCF, RAD21, and LMNB1 (left to right, respectively). Chromosome paths are rendered as grey tubes, with the *p*- and *q*-arms of chromosome 6 shown in dark and light gray. Semitransparent colored isosurfaces represent spatial accumulations of CUT&Tag peak signal, generated by placing Gaussian kernels along the reconstructed chromatin path with amplitudes proportional to peak magnitude.

After filtering, 81,650 chromatin loops were retained for differential analysis. HCoV-229E infection altered a relatively small subset of these interactions, with 294 loops gaining contact strength (fold-change > 0.5, and adjusted *p-*value < 0.05) and 306 loops losing contacts (fold-change < -0.5, adjusted *p*-value < 0.05, Figure 4F). Loops gaining contacts post infection are, on average, approximately 1 Mb longer than loops losing contacts (*p*-value < 0.0001, permutation test; Figure 4G, I), consistent with increases in interactions across greater genomic distances observed in the full Hi-C maps. Furthermore, on a log scale, the distribution of loop lengths also differed between these groups: loops gaining contacts show a bimodal distribution, with enrichment of both proximal (< 100 kb) and distal (>3 Mb) interactions, whereas loops losing contacts were unimodal and concentrated at intermediate distances (300 to 500 kb; Figure 4H). These patterns suggest that infection preferentially strengthens interactions at both short and long genomic distances while weakening a subset of intermediate-range loops. Finally, we tested whether infection-associated changes in chromatin looping differ between 24 and 48 HPI using a condition-by-time interaction model. No loops exhibit a significant condition-by-time interaction at an FDR threshold of α = 0.05, indicating that the direction of infection-associated changes in looping was generally consistent across the time points. As such, infection selectively remodels a small fraction of chromatin loops, with preferential strengthening (increase in contacts) of longer-range interactions consistent with boarder infection-associated changes in 3D organization.

### Chromatin structural protein occupancy is temporally dynamic during infection

Chromatin looping is mediated in part by chromatin binding proteins that organize and stabilize interactions between distal genomics elements, thereby imparting significant structure (Figure 1B). CTCF and the cohesin complex, including RAD21, play established roles in formation, loss, redistribution, and maintenance of loops, while LMNB1 contributes to higher ordered genome organization through interactions between chromatin and the nuclear lamina [^22,24^]. Changes in genomic distribution of these proteins may therefore contribute to infection-associated gains and losses in loop contact strength observed in our Hi-C analysis. To investigate these relationships, we used CUT&Tag to profile the occupancy of CTCF, RAD21, and LMNB1 across the HCoV-229E infection time course (see Methods, Figure 1B). Occupancy profiles show reduced CTCF and RAD21 binding associated with loops losing contacts (Figure 4C), along with decreases in LMNB1 occupancy associated with loops gaining contacts (Figure 4D). Given these initial observations near dynamic chromatin loops, we examined genome-wide changes in CTCF, RAD21, and LMNB1 occupancy to determine whether redistribution of these structural proteins accompanied infection-induced changes in chromatin organization.

CUT&Tag profiles showed high reproducibility across biological replicates, supporting subsequent analysis of protein occupancy across the infection time course (Sup. Figure 7). PCA of the combined profiles separated LMNB1 from CTCF and RAD21 (along PC_1_ explaining 31.17% of the variation), while also distinguishing mock-control and 229E infected samples (Figure 1B, E). The closer relationship between CTCF and RAD21 profiles is consistent with their coordinated roles in chromatin looping (Figure 1B). Infection-induced separation was retained when each protein was analyzed independently (Figure 5A). As an additional measure of assay quality, mean fraction of reads in peaks (FRiP) were scored as 0.42, 0.45, and 0.23 for CTCF, RAD21, and LMNB1 assays, respectively, with LMNB1 showing lower enrichment overall, particularly following infection (Sup. Table 1). The FRiP measures the proportion of sequencing reads mapping to called peaks, providing an indication of target-associated signal enrichment relative to background. HCoV-229E infection was associated with a significant reduction in detectable peak numbers, with a significant interaction between infection status and time point (three-way ANOVA, *p*-value = 0.024), consistent with greater reductions at 48 HPI (Figure 5C). Similarly, FRiP scores decreased following infection, ranging from a maximum of 0.67 in mock controls to approximately 0.11 in infected samples (Figure 5D). Three-way ANOVA revealed a significant effect of infection on FRiP (*p*-value = 1.11 × 10⁻¹⁰), together with a significant interaction among infection status, time point, and protein (*p*-value = 0.047), indicating that temporal patterns of infection-associated enrichment changes differed among the three proteins. These findings suggest widespread changes in CUT&Tag enrichment following HCoV-229E infection, with effects that become more pronounced over time and vary among CTCF, RAD21, and LMNB1.

**Figure 7:**
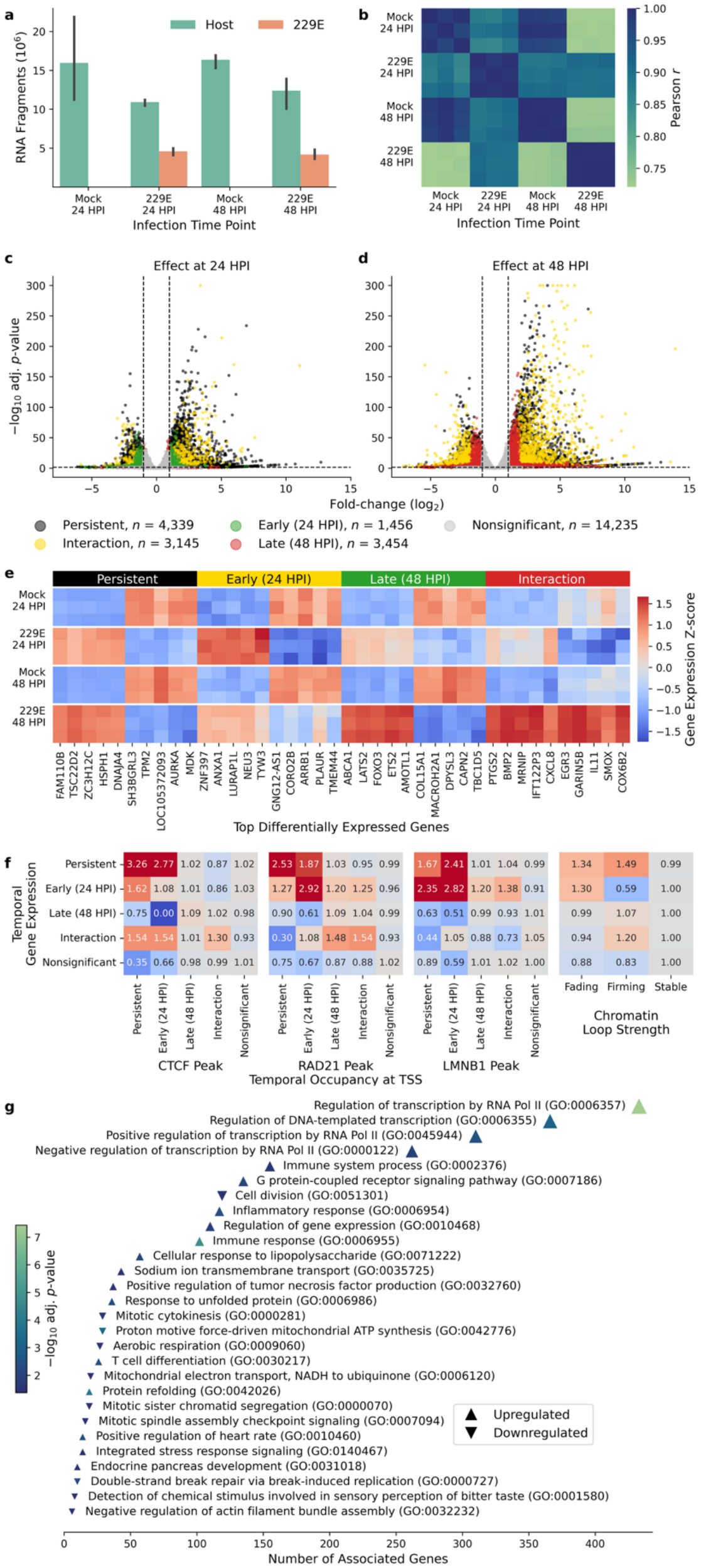
Host transcriptomics post viral challenge. **a**) Valid RNA fragment counts (y-axis) across samples from the infection time course (x-axis). Teal bars show the mean valid fragment counts across samples mapping to the host (T2T) genome. Orange bars show read pairs mapping to the HCoV-229E RNA sequence. Black lines show variation of individual replicates. **b**) Between sample correlation analysis showing replication across samples green to dark blue colors indicate strong correlation and replication of gene expression counts. **c**) Temporal, differential analysis of RNA fragments. A volcano plot displays the change in gene expression at 24 HPI. Colors depict genes with effects that are persistent (significant change in expression at both 24 and 48 HPI, black points), have a significant interaction across time (yellow), an effect only at 24 HPI (early, green points), and later at 48 HPI (late, red dots). Grey points show genes with no significant change in occupancy post infection. **d**) Results from differential analysis (as in E) but displaying the estimated change in effect at 48 HPI. In C and D black and dashed lines show detection threshold in fold-change (vertical lines) and significance (horizontal). **e**) Gene expression Z-scores across samples (y-axis) for each of the top five differential expressed genes per gene effect class and direction of fold-change (horizontal, colored bars). Red to blue colors depict deviations away from the mean expression. **f**) Enrichment analysis from association testing between structural protein dynamics (first three heatmaps), loop strength (last heat map), and temporal gene expression dynamics. Temporal changes in structural proteins significantly follow temporal changes in gene expression. The final heat map shows similar association analysis between chromatin loop dynamics and gene expression. **g**) Gene ontology analysis of significant differential genes. The GO terms associated with biological processes found to be significantly enriched are shown. The position and size of triangles denote the number of associated genes (x-axis) and overall portion within the full set of differential expressed genes. The up or down direction and color of triangles indicate direction of fold-change and overall enrichment significance (respectively). The description and GO term of each biological processes is annotated next to the number of associated genes.

Across all samples, peak calling identified an average of 38,252 CTCF, 49,317 RAD21, and 34,945 LMNB1-enriched peaks across biological replicates, time points, and infection conditions (Sup. Table 1), with approximately 20% of peaks overlapping across protein profiles (Sup. Figure 8). Modeling the localization and density of peaks in 3D space shows similar patterns of overlap between the three proteins, with a large increase in the shared domains in 3D models of infected chromosomes at 48 HPI (Figure 6). Overlap between CTCF and RAD21 is consistent with their coordinated roles in chromatin looping and organization, while overlap with LMNB1, may reflect the positioning of CTCF at the boundaries of lamina-associated domains [^3,22^]. Peaks also overlap several annotated genomic features, with a substantial proportion occurring at transcription start sites (TSS) (Sup. Table 2). Examination of CTCF, RAD21, and LMNB1 protein profiles at TSS showed modest reductions in occupancy following infection at 24 HPI. LMNB1 showed lower occupancy than RAD21 and CTCF at TSS (Figure 5B), consistent with its broader association with transcriptionally inactive chromatin domains [^22,31^]. By 48 HPI, separation between mock-control and 229E-infected profiles was more pronounced for CTCF and RAD21, indicating a greater reduction in occupancy around TSS later in infection (Figure 5B).

To quantify the changes in CTCF, RAD21, and LMNB1 occupancy genome-wide, we performed differential analysis of the CUT&Tag profiles separately for each protein, using fragment counts within individual peaks as a measure of protein occupancy. Given the separation between mock-control and 229E-infected samples (observed by PCA), we examined infection induced changes at 24 and 48 HPI and temporal patterns across the infection time course, fitting a full interaction, parametric model to the peak count profiles per protein (See Methods). For each protein, we identified several thousand peaks with differential occupancy across time (Figure 5E, F). For CTCF and LMNB1, only a few hundred peaks showed persistent changes at both time points, whereas RAD21 exhibited over 1,000 peaks with persistent changes across both time points. While a few hundred peaks had significantly differential occupancy at 24 HPI, substantially more were identified at 48 HPI across the three proteins, accompanied by a broader range in fold changes (Figure 5F). Furthermore, several thousand peaks showed significant infection by time interactions, indicating dynamic protein occupancy patterns in which the response to infection differed between 24 and 48 HPI (Figure 5E, F). Thus, HCoV-229E infection induces substantial redistribution of CTCF, RAD21, and LMNB1 occupancy, with the greatest changes occurring during late infection.

Having identified changes in CTCF, RAD21, and LMNB1 occupancy across the infection time course, we next examined whether differential peaks preferentially associate with specific genomic features. For each protein, we employed a chi-square test of independence with genome-wide permutation to compare the observed distribution of differential peaks across annotated genomic features, including TSS, TES, exons, and introns, with their expected distributions. Differential occupancy was significantly associated with genomic location for all three proteins (*p*-value < 0.0001; Figure 5H, Sup. Figure 9). Notably, peaks with increased occupancy following infection were enriched at TSS, with CTCF, having nearly twice the number of peaks associated with TSS than expected. Increased LMNB1 occupancy was also enriched at TSS, which was unexpected, given the comparatively low LMNB1 signal around TSS observed in the aggregate profiles (Figure 5B). Conversely, peaks with decreased occupancy following infection were depleted at TSS (Figure 5H). Thus, despite the overall reduction in protein enrichment following infection, regions gaining CTCF, RAD21, or LMNB1 occupancy were preferentially associated with transcriptional start sites post infection.

We next extended this analysis to determine whether temporal patterns of differential occupancy were similarly associated with genomic context. Using the same chi-square and permutation framework, we compared the distribution of temporal occupancy patterns across annotated genomic features. Peaks with significant infection-by-time interactions were strongly enriched at TSS for CTCF, indicating that the effect of HCoV-229E infection on CTCF occupancy at TSS was particularly dynamic and differed significantly between 24 and 48 HPI, either in the magnitude or direction of the response (Sup. Figure 10). A similar pattern was observed for RAD21 and LMNB1, with temporally dynamic peaks even more strongly enriched at TSS. In contrast, early differential peaks, representing infection-associated changes at 24 HPI, were enriched at introns for both RAD21 and LMNB1. Furthermore, LMNB1 had strong enrichment of early differential peaks near TES (transcription end sites) (Sup. Figure 10). Across all three proteins, the temporal patterns of differential occupancy were significantly associated with annotated genomic features (*p*-value < 0.0001, permutation of associations), demonstrating that infection-associated redistribution of these proteins depends on both the genomic context and infection progression. In addition to these spatiotemporal patterns, we also observed a consistent relationship between differential protein occupancy and peak size for all three proteins. Peaks with significantly increased occupancy post 229E infection were broader than those with significantly decreased occupancy (*p*-value < 0.0001, permutation of mean differences, Figure 5G), with mean differences in peak width ranging from 165 to 195 base pairs. Regions gaining CTCF, RAD21, or LMNB1 occupancy following infection differed in their genomic and temporal distributions, as well as the spatial extent of protein enrichment.

### Chromatin loops fading in strength are associated with decreased protein occupancy during infection

Given the established roles of the structural proteins, CTCF, RAD21, and LMNB1, we next examined how infection impacts the relationship between these proteins and chromatin loop strength. For each of the identified chromatin loops retained after filtering, we identified the nearest CUT&Tag peak for each structural protein relative to loop anchors. Using the chi-square test of independence with permutation testing, we found significant, non-random associations between changes in protein occupancy for all three proteins and changes in loop strength (increases or decreases) post infection (*p*-value < 0.0001, permutation of association, Figure 5I). The relationship between protein occupancy and loop strength differed among the three proteins. Decreased CTCF occupancy is significantly enriched among loops with reduced contact frequency or fading strength (Figure 5I, Sup. Figure 11). In contrast, chromatin loop dynamics and RAD21 occupancy (in either direction) has a more pronounced relationship with increased enrichment among loops gaining contact or firming in strength, and decreased occupancy among fading loops (Figure 5I, Sup. Figure 11). LMNB1 showed a strong association between decreased occupancy and reduced loop contact frequency (fading), although increased LMNB1 occupancy was not similarly associated with strengthened loops. Thus, while impacts to chromatin loop strength due to infection are associated with redistribution of the occupancy of structural proteins, RAD21 demonstrates the strongest relationship with loop reorganization, either firming or fading (Figure 5I, Sup. Figure 11).

### Structural protein occupancy shifts with chromatin compartment states

We next examined whether changes in structural protein occupancy were also associated with changes in higher-order chromatin compartment organization post viral challenge with 229E. Per infection timepoint, the chromatin compartment identity was estimated every 100 kb from the average eigenvalue representing compartment score in that region, with positive values indicating the A compartment and values at or below zero as the B compartment. Between paired mock and 229E infected samples, we next calculated the transition in compartment state, with 100 kb regions scored as remaining in either A or B compartment states (A-A and B-B) and shifting from A to B compartment or B to A (A-to-B or B-to-A, respectively) post infection. We then used chi-squared tests of independence to determine if infection-induced changes to protein occupancy were associated with compartment transitions (Sup. Figure 12A). At 24 HPI, CTCF occupancy was independent from compartment changes (Sup. Figure 12C, D); however, by 48 HPI, CTCF occupancy showed the expected relationship with shifts in compartment identity, where regions that transition from B-to-A post infection are enriched for peaks with increased CTCF occupancy and depleted of those with decreased occupancy (Sup. Figure 12B). Conversely, at 48 HPI, regions shifting from A-to-B (active to inactive) compartments are enriched for peaks losing CTCF occupancy and slightly depleted for peaks gaining occupancy (Sup. Figure 12B). At 24 HPI, RAD21 displays a significant and strong association with changes in compartment assignment, where increased occupancy is enriched in regions transitioning from B-to-A, and modestly enriched in regions remaining in the B compartment (Sup. Figure 12B, C). By 48 HPI, increased RAD21 occupancy is significantly enriched in B compartments and compartments shifting in identity, either A-to-B or B-to-A (Sup. Figure 12B). LMNB1 exhibits a less conventional relationship with compartment identity. At 24 HPI, peaks with dynamic shifts in occupancy (in either direction) are enriched in unchanging B compartment and depleted in A-A compartments (Sup. Figure 12B). At 48 HPI, there is a significant inversion of this relationship (Sup. Figure 12C) with increasing occupancy of LMNB1 enriched in A compartments and peaks losing LMNB1 occupancy in every other region. LMNB1 is traditionally associated with peripheral, transcriptionally repressed chromatin environments; however, the CUT&Tag data does not preclude areas that are not tethered to the nuclear lamina. Overall, changes in CTCF, RAD21, and LMNB1 occupancy have distinctive relationships with compartment transitions post infection.

### HCoV-229E infection induces temporally distinct host transcriptional responses

To understand the impact of infection on the relationships between chromatin architecture and structural protein occupancy and host functional responses, we generated gene expression profiles via RNA-seq (Figure 1B). After processing, quality control checks and filtering, we identified on average 10 million high-quality paired-end reads from sequencing experiments (Figure 7A, Sup. Figure 13). Viral transcripts were detected exclusively in the HCoV-229E samples, confirming infection. Expression profiles displayed strong concordance among replicates (Figure 7B). To characterize transcriptional changes across the infection time course, we performed parametric modeling of RNA-seq counts to identify genes with significant transcriptional responses to infection. Rather than performing separate differential expression analyses at each time point, we fitted a full, interactive model that incorporated infection by timepoint effects, along with their interactions. This model allows us to identify genes with persistent changes in expression, those differentially expressed at 24 or 48 HPI, and genes that have significant infection-by-time interactions, demonstrating that the functional response to HCoV-229E is, in part, predicated on infection progression. As observed in the temporal-differential analysis of structural protein occupancies, we identified 4,339 genes with persistent differential expression, 1,456 genes differentially expressed only at 24 HPI, and 3,454 genes differentially expressed only at 48 HPI. An additional 3,145 genes exhibited significant infection-by-time interactions, indicating that the magnitude or direction of their transcriptional response differed between 24 and 48 HPI (Figure 7C-E). Together, these categories account for 47% of the expressed genes, demonstrating extensive and temporally dynamic and distinct transcriptional responses to infection. These findings are consistent with changes in transcriptional regulation during HCoV-229E infection as reported by others [^32^] and provide additional context for examining the relationships between chromatin organization and gene expression.

Gene ontology (GO) enrichment analysis of differentially expressed genes identified processes consistent with established host responses to coronavirus infection (Figure 7G; Sup. Figure 14). Upregulated genes were enriched for processes associated with transcriptional regulation, immune and inflammatory responses, and integrated cellular stress signaling. Within the molecular function ontology, several significantly enriched terms were associated with RNA polymerase II-related regulation, including RNA polymerase II-specific DNA-binding activator and transcription factor activity and cis-regulatory region sequence-specific DNA binding (Sup. Figure 14C). In contrast, downregulated genes were enriched for processes involved in cellular division, mitotic regulation, and mitochondrial energy metabolism, including oxidative phosphorylation, with corresponding enrichment of genes associate with mitochondrial electron transport and NADH dehydrogenase (ubiquinone) activity, also consistent with infection-associated metabolic reprogramming in host cells. Collectively, these transcriptional profiles demonstrate broad changes in host transcriptional regulation, immune response, and metabolic pathways consistent with expected functional outcomes of coronavirus infection; therefore, they provide a basis for examining how temporal changes in gene expression relate to chromatin architecture and structural protein occupancy for this study.

### CTCF, RAD21, and LMNB1 show distinctive relationships with host gene expression post infection

Given the established role of structural protein CTCF in chromatin organization and transcriptional regulation, we next interrogated the temporal association of CTCF occupancy with changes in host gene expression during HCoV-229E infection. Using chi-squared tests of independents, we compared temporal differential patterns of CTCF occupancy at TSS relative to corresponding gene expression patterns across the infection time course. There is a significant association between CTCF occupancy and gene expression (*p*-value < 0.0001; Figure 7F, Sup. Figure 15). Specifically, CTCF peaks showing persistent changes in occupancy (in either direction) at both timepoints are enriched at genes with persistent differential expression (Figure 7F, Sup. Figure 15). Similarly, dynamic CTCF peaks with significant infection-by-time interactions are enriched at genes with temporally dynamic transcriptional responses (i.e., genes upregulated at 24 HPI and downregulated at 48 HPI (or vice versa). Interestingly, CTCF peaks with differential occupancy at 24 HPI are also enriched at genes with persistent changes in expression across both time points. RAD21 is a core component of the cohesin complex, which mediates loop extrusion and contributes to the spatial organization of regulatory elements involved in transcription [^33,34^]. Thus, it is not surprising that it has a similar temporal relationship with gene expression as CTCF, with significant enrichments between changes in occupancy at TSS and persistent differential gene expression across the time course (*p*-value < 0.0001; Figure 7F, Sup. Figure 15). However, unlike CTCF, RAD21 displays additional associations with time-specific occupancy changes and gene expression. In particular, RAD21 peaks exhibiting differential occupancy specifically at 24 HPI are enriched near genes with corresponding time-specific changes in expression. In contrast, RAD21 peaks with differential occupancy at 48 HPI are enriched near genes whose transcriptional response to infection differs significantly with time (Figure 7F, Sup. Figure 15). Thus, the relationships between RAD21 occupancy and gene expression vary with the timing of infection-associated changes.

Unlike CTCF and RAD21, LMNB1 is a major component of the nuclear lamina and contributes to higher-order genome organization through interactions with chromatin at the nuclear periphery [^24^]. Despite these distinctions in structural functions, temporal changes in LMNB1 occupancy at TSS show significant relationships with differential gene expression, as observed for RAD21 and CTCF (*p*-value < 0.0001, Figure 7F, Sup. Figure 15). However, LMNB1 exhibits its own distinctive pattern, with differential occupancy peaks depleted near genes with significant infection-by-time transcriptional response, which differs from patterns observed for CTCF and RAD21. Instead, differential occupant LMNB1 peaks are enriched at TSS of genes that show early (24 HPI) differentially activity. Collectively, we observe that CTCF, RAD21, and LMNB1 each have a distinct and nuanced temporal relationship with gene expression during infection, suggesting changes in structural protein occupancy are closely associated with the progression of host transcriptional responses during infection.

Having established that the temporal patterns of structural protein occupancy and gene expression are associated, we next examined whether gains or losses in protein occupancy at TSS are preferentially associated with specific transcriptional changes. Using genome-wide, chi-squared tests of independence, we compared changes in protein occupancy at the TSS with up or downregulation of gene expression across the time course. There are significant associations in the direction and dynamics of temporal gene expression with each set of peaks across CTCF, RAD21, and LMNB1 (*p*-value < 0.0001, Sup. Figure 16). For CTCF, increased occupancy at TSS is modestly (but significantly) enriched at genes exhibiting significant infection-by-time interactions. However, increased CTCF occupancy was not enriched at genes upregulated specifically at 24 HPI, and genes downregulated at this time point were underrepresented among those gaining CTCF occupancy. Thus, increased CTCF occupancy at TSS does not necessarily correspond to increased gene expression during HCoV-229E infection. RAD21 has a similar pattern: occupancy at TSS is enriched at genes with significant infection-by-time interactions. In contrast, decreased RAD21 occupancy is enriched at genes downregulated specifically at 24 HPI and at genes persistently downregulated across both time points (Sup. Figure 16). Thus, RAD21 occupancy gains were preferentially associated with temporally dynamic transcriptional responses, whereas occupancy losses were associated with transcriptional downregulation. Finally, LMNB1 has the most distinctive directional relationships with gene expression: increased occupancy at TSS was underrepresented at persistently upregulated genes but enriched at genes downregulated specifically at 24 HPI or persistently across infection. Conversely, loss in LMNB1 occupancy at TSS is enriched nearly two-fold at genes upregulated specifically at 24 HPI or persistently across the time course (Sup. Figure 16). Unlike CTCF and RAD21, LMNB1 has a more consistent inverse relationship to expression, where increased occupancy is associated with downregulation and decreased occupancy is associated with upregulation of expression.

### Changes in LMNB1 domains are associated with gene expression during infection

Lamin-B1 associated domains (LAD) are broad genomic regions that interact with the nuclear lamina and are generally enriched in transcriptionally inactive chromatin [^22,24,31^]. Given the relationship between LMNB1 peak occupancy at TSS and differential gene expression, we explored whether changes in larger LADs similarly relate to transcriptional responses during infection. To identify putative LADs, neighboring LMNB1 peaks from CUT&Tag analysis separated by less than 100 kb were grouped, generating a total of 15,614 total LADs. Across the infection time-course and replicates, the average number of LADs ranged from 2,902 to 4,576, with the largest number of LADs in mock infected samples at 24 HPI. Corresponding with the variation in overall LAD count, the average size of LADs starts at 118 kb in mock infected samples and was reduced to an average of 85 kb in 229E-infected samples. Having identified infection-associated changes in LAD organization, we next examined whether genes that remained within LADs, remained outside LADs, or transitioned between these states exhibited distinct patterns of gene expression. Analysis of independence shows a significant yet modest association between changes in LAD assignment and differential gene expression (*p*-value < 0.0001, Sup. Figure 17). Specifically, genes that overlapped LAD regions in mock-infected cells, but no longer overlap with these regions following infection, tend to be significantly upregulated. This relationship was strongest at 24 HPI and held significant across the time-course. Further, genes that never overlapped with a LAD during the course of infection are also likely to be upregulated across the infection time-course. Although this relationship is weaker than others observed for chromatin loops and compartment transitions, it suggests that LMNB1-associated chromatin organization may accompany host transcriptional responses to infection.

### Dynamic chromatin architecture reflects host transitional responses during infection

As we have established the relationship between structural protein occupancy, LMNB1-associated domains, and host gene expression, we analyzed whether changes in higher-order chromatin architecture are similarly associated with transcriptional responses during infection. This analysis was conducted separately for effects at 24 and 48 HPI, and using the average compartment assignment across replicates, with genes classified as up or downregulated or invariant. Using chi-squared tests of independence, we observe a non-independent, significant relationship between compartment transitions and gene expression. At 24 HPI, regions shifting from open (A) to closed (B) states were enriched for downregulated genes (Sup. Figure 18) with significant depletion of upregulated genes. Conversely, regions transition from B to A compartment are modestly enriched in upregulated genes. Interestingly, regions that remained in the B compartment across the time course are modestly (though significantly) enriched for upregulated genes during infection. Similar to temporal patterns of LAD-associated changes, the nonindependence in compartment shifts (while statistically significant) was not as strong at 48 HPI, with both down and upregulated genes showing a week enrichment with chromatin compartments shifting from A to B states. Overall, changes in compartment identity generally correspond to the expected transcriptional patterns, although transcriptional upregulation can also occur within regions that retain B compartment identity during infection.

Finally, we examined whether infection-induced changes in chromatin loop strength were similarly associated with transcriptional responses during HCoV-229E infection. Using chi-squared tests of independence, we found a significant relationship between changes in chromatin loop contact frequency and differential gene expression (*p*-value < 0.0001, 10,000 chromosome-based, circular permutations, Figure 7F, Sup. Figure 19). Specifically, chromatin loops gaining contact strength (firming) following infection are significantly enriched at genes with persistent upregulation across the time course, while both genes downregulated specifically at 24 HPI and those that did not change in expression over the course of infection are underrepresented among these strengthened loops. Conversely, chromatin loops losing contact strength (fading) are enriched at genes with persistent downregulation (*p*-value < 0.0001, 10,000 chromosome-based, circular permutations, Sup. Figure 20). Overall, our findings demonstrate that infection induced changes in chromatin loop strength preferentially occur near genes with corresponding changes inexpression, providing a spatial relationship between local chromatin architecture and transcription during HCoV-229E infection.

## Discussion

The three-dimensional organization of the genome is increasingly recognized as a critical regulator of gene expression and cellular function. Across biological systems, structure and function are intimately linked, from proteins and macromolecular complexes to chromosomes and whole genomes [^35,36^]. In eukaryotic cells, the genome is hierarchically organized into chromosome territories, chromatin compartments, topologically associating domains (TADs), and chromatin loops, each contributing to the spatial arrangement of genetic information [^37^]. These structures are not static; rather, they are dynamically remodeled in response to intrinsic cellular programs such as differentiation and cell cycle progression as well as external perturbations, including pathogen exposure [^9,11,38–40^]. Viral infection represents a particularly potent perturbation, as viruses can manipulate host cellular processes to establish conditions favorable for replication and persistence. While it’s well known that viruses alter host gene expression, the genome-wide structural mechanisms underlying these transcriptional responses, and whether viruses exploit or disrupt the relationships between chromatin architecture and gene regulation, remain poorly understood, particularly for coronaviruses.

Here, we demonstrate that HCoV-229E infection induces progressive remodeling of host genome architecture across multiple scales of chromatin organization, accompanied by substantial changes in structural protein occupancy and host gene expression. These architectural changes become particularly pronounced at 48 HPI, including increased inter-chromosomal interactions, redistribution of chromatin compartments, and selective changes in chromatin loop strength. Concurrently, the structural proteins CTCF, RAD21, and LMNB1 exhibit distinct temporal and spatial patterns of occupancy, with each protein showing different relationships with chromatin organization and transcriptional responses. Importantly, the relationships between structural protein occupancy and gene expression reveal unexpected, noncanonical patterns, suggesting that infection alters the established regulatory relationships between chromatin structure and function. Collectively, our findings support a model in which HCoV-229E infection produces a distinctive nuclear environment, resulting in measurable consequences in transcriptional regulation reflecting both host responses to infection and potential viral manipulation of chromatin organization to support productive infection.

One of the most striking observations from this study is the progressive alteration of chromosome-scale organization during HCoV-229E infection. At 24 HPI, chromatin contact profiles remain relatively similar to mock-infected cells, and substantial changes emerge by 48 HPI. In particular, the proportion of inter-chromosomal contacts significantly increases, suggesting a redistribution of interactions among chromosome territories. These territories typically maintain a degree of spatial segregation within the nucleus with interactions occurring more frequently within chromosomes than between them. The increase in inter-chromosomal contacts therefore suggests that infection interferes with canonical nuclear organization and may reflect large-scale reconfiguration of the host genome in response to stress induced by the virus. Although these changes are substantial, they are comparable in magnitude observed during major developmental transitions reported during human cardiomyocyte differentiation, where inter-chromatin contacts can change from 30% to 50% [^41^], though previous studies demonstrate other viruses impart even fewer (<10%) yet impactful changes to chromatin structure [^40^]. Nevertheless, the increased frequency of interactions (nearly above 20%) between chromosomes in response to coronavirus represents a considerable perturbation of higher-order genome organization, particularly given the normally constrained nature of chromosome territories [^1^].

At intermediate genomic scales, infection induces significant alterations in chromatin contacts and compartment organization. While only a subset of genomic regions (∼9,000) exhibits significant changes in contact frequency, these changes encompass thousands of loci distributed throughout the genome. Increased interactions preferentially occur between more distally separated genomic regions, suggesting that infection redistributes chromatin away from shorter-range contacts. Chromatin compartment assignments remain relatively stable at 24 HPI but diverge substantially by 48 HPI: specifically, the proportion of regions assigned to the B compartment, which is traditionally transcriptionally inactive, substantially decreases. Three-dimensional chromosome modeling further illustrates these changes, revealing a redistribution of regions between transcriptionally distinct environments. In contrast, studies of herpes simplex virus type 1 (HSV-1) infection have demonstrated that substantial reorganization of host chromatin occurs despite relatively stable A/B compartment identities, suggesting that the extent of compartment remodeling may differ across viral infections [^42^]. Our observations support a model in which HCoV-229E infection selectively reorganizes chromatin across scales, targeting regions whose structural reconfiguration may influence transcriptional outcomes and establish a nuclear environment favorable for viral replication.

In contrast to the extensive changes observed at chromosome and domain scales, chromatin loops were comparatively resilient to infection. While we identified more than 80,000 loops, only ∼600 exhibited significant changes in contact strength. Interestingly, loops gaining and losing contact strength differed in their genomic distance distributions, with strengthened loops spanning a broader range of genomic distances, including more long-range interactions, whereas weakened loops were concentrated at shorter to intermediate distances. On average, loops gaining contact strength were significantly longer than those losing strength, consistent with the increased frequency of long-range chromatin interactions observed at larger genomic scales. This observation has been reported in response to HSV-1 infection, where the preferential formation of longer-range interactions occurs with the relative preservation of looping architecture [^42^]. Further, selective remodeling of chromatin loops has also been demonstrated during influenza A virus infection, where alterations in specific regulatory interactions were associated with changes in host transcription and viral replication [^43^]. Our findings suggest that coronavirus also selectively alters chromatin interactions across genomic distances while leaving much of the existing looping architecture intact. The relative stability of chromatin loops, despite substantial changes in higher-order genome organization, raises the possibility that local chromatin interactions are selectively maintained or reorganized during infection across multiple viruses, potentially preserving regulatory relationships necessary for host cell function or viral replication.

Three-dimensional chromatin architecture relies heavily on the structural proteins that physically organize and constrain the genome into loops and domains that serve to regulate gene expression, DNA repair, and chromosome segregation [^2,23,33,34,44^]. Virus-induced redistribution of chromatin-associated proteins has been previously observed during influenza A infection, where transcriptional readthrough was associated with cohesin displacement and disruption of local chromatin organization [^45^]. Similarly, here we observed alterations in the occupancy of the structural proteins CTCF, RAD21, and LMNB1 were closely associated with changes in chromatin architecture during HCoV-229E infection. All three proteins exhibit widespread changes in genomic occupancy following infection, accompanied by an overall reduction in the number of detectable peaks that become more pronounced at 48 HPI. Notably, despite the reduction in protein enrichment, regions gaining occupancy were preferentially enriched near TSS, suggesting that infection may redistribute these proteins toward specific regulatory regions. Further, regions gaining occupancy were generally broader than those losing occupancy across all three proteins, potentially reflecting local nucleosome repositioning or chromatin remodeling during infection [^11,40,46^].

In this study, coronavirus infection alters the machinery responsible for organizing chromatin and maintaining genome architecture, with preferential changes occurring near gene regulatory regions. Among the three proteins, RAD21 exhibited the strongest association with changes in chromatin loop strength. Loops with increasing strength (firming) were enriched near RAD21 peaks with increased occupancy, whereas loops losing strength (fading) were enriched near peaks with decreased RAD21 occupancy. These observed relationships were several-fold greater than expected by chance, supporting the established role of cohesin in mediating chromatin loop extrusion and maintenance [^23^]. Other experimental studies have demonstrated similar outcomes where cohesin depletion results in widespread loss of chromatin loops and domain organization, while leaving compartmentalization comparatively intact [^23^]. In contrast, CTCF displayed a more asymmetrical relationship, with reduced occupancy preferentially associated with loop weakening, while increased occupancy showing little association with strengthened loops. LMNB1 dynamics showed a similar relationship between decreased occupancy and loop weakening, suggesting that while lamina-associated mechanisms support structural reconfiguration during infection, they play a more limited role in loop formation itself. As such, infection induces loop remodeling involving cohesin occupancy, while CTCF and LMNB1 are more closely tied to maintenance or weakening of existing chromatin interactions.

The relationship between chromatin structure and transcription becomes particularly apparent when integrating chromatin organization, structural protein occupancy, and RNA-seq datasets. Host genes exhibit diverse temporal responses to HCoV-229E infection, including early, late, persistent, and temporally dynamically transcriptomic profiles. These transcriptional responses are significantly associated with corresponding changes in CTCF, RAD21, and LMNB1 occupancy at TSS, although the temporal and directional relationships differ among the three proteins. For CTCF, persistent changes in occupancy are enriched at genes with persistent differential expression, while temporally dynamic occupancy changes are associated with genes exhibiting significant infection-by-time interactions. However, increased CTCF occupancy does not necessarily correspond to increased transcription, suggesting that its relationship with gene expression depends upon the temporal and regulatory context [^47^]. RAD21 exhibits similar temporal relationships, but with additional associations between occupancy changes at 24 HPI and early transcriptional responses. Notably, gains in RAD21 occupancy are enriched at genes exhibiting significant infection-by-time interactions, while loss of RAD21 occupancy is associated with early and persistently downregulation of expression. In contrast, LMNB1 has a consistently inverse relationship with gene expression as observed in other studies [^48^]; increased occupancy is associated with downregulation and decreased occupancy is associated with upregulation. Importantly, despite infection-induced changes in structural protein occupancy, the relationships between RAD21 and LMNB1 occupancy and gene expression remain broadly consistent with the established roles of cohesin in facilitating regulatory interactions and the nuclear lamina in maintaining transcriptionally repressive chromatin environments [^22,24,25^]. The structure-function relationships between these proteins and transcription, is not uniform during infection, but reflects the distinct regulatory functions of CTCF, RAD21, and LMNB1.

Changes in chromatin looping also corresponded closely with transcriptional outcomes during infection. Loops gaining strength following infection are significantly enriched with persistently upregulated genes, whereas loops losing strength were enriched near genes exhibiting persistent downregulation. These observations suggest that infection-associated loop remodeling contributes to the establishment or maintenance of altered gene expression states, although the direction of causality remains unresolved. Notably, other studies have reported that extensive disruption of chromatin loops and domains induces comparatively modest effects on transcription, suggesting that genome architecture changes are not invariably accompanied by corresponding functional responses [^23^]. As such, our findings likely represent a specific structure–function association in response to coronavirus. In contrast to looping, compartment switching has a more complex relationship with gene expression. Regions transitioning from A to B compartments were enriched for downregulated genes, while B-to-A transitions showed a modest enrichment of upregulated genes, consistent with the established, but not deterministic, relationship between compartment identity and transcriptional activity [^1,26^]. Interestingly, regions that remained within B compartments were also modestly enriched for upregulated genes, suggesting that transcriptional activation can occur without a corresponding shift toward an A compartment environment. Thus, compartment transitions may provide a permissive chromatin environment rather than acting as direct drivers of gene regulation. Together, loops and compartments are associated with transcriptional responses, but the nature of their relationship with gene expression differs across genomic scales.

Alterations in lamina-associated domains (LADs) similarly exhibited relationships with transcriptional activity across infection, although these associations were more modest than those observed for chromatin loops and compartment transitions. Genes that remained within LADs generally exhibited unchanged expression, whereas genes that lost their association with these regions following infection were more frequently upregulated. These findings are consistent with the established association between lamina-associated chromatin and transcriptional repression [^25^], suggesting that infection-induced changes in LADs may contribute to selective gene activation. However, these domains were inferred from clustered LMNB1 peaks calculated from CUT&Tag sequencing rather than direct measurements of chromatin interactions with the nuclear lamina; therefore, we cannot determine if changes in LMNB1 occupancy reflect physical repositioning of genomic regions associated with the nuclear envelope.

Functional analysis of differentially expressed genes further supports a coordinated host response involving immune signaling, cellular stress pathways, transcriptional regulation, and mitochondrial function. Enrichment of immune and stress-response pathways is consistent with activation of host defense mechanisms, while changes in RNA polymerase II-associated transcriptional regulatory functions suggest extensive transcriptional reprogramming during infection. Concurrent downregulation of genes involved in mitochondrial electron transport, aerobic respiration, and NADH dehydrogenase activity is consistent with infection-associated metabolic reprogramming, potentially reflecting both the host’s attempts to redirect cellular resources and viral strategies for manipulating cellular metabolism. Together, these transcriptional responses are consistent with established host responses to coronavirus infection [^13,19^] and provide biological context for the changes in chromatin organization observed during HCoV-229E infection.

A central challenge in studies of chromatin architecture is determining causality between structure and function. It remains unclear whether chromatin architecture actively drives transcriptional responses or whether transcriptional demands reshape genome organization. These relationships may be particularly complex during viral infection, when host regulatory pathways are simultaneously responding to infection and potentially being manipulated to support viral replication. The coordinated relationships among chromatin contacts, structural protein occupancy, compartment transitions, lamina-associated regions, and gene expression raise the possibility of a dynamic regulatory feedback system in which genome organization and transcription continuously influence one another. However, disentangling whether these changes reflect host defense mechanisms, viral manipulation of cellular regulatory machinery, or a combination of both remains an important challenge. While the analyses presented here reveal significant relationships across multiple layers of genome organization, they likely represent only a fraction of the biological information contained within these data. The integration of Hi-C, CUT&Tag, RNA-seq, and 3D genome modeling generates a complex, multidimensional representation of host-pathogen interactions that cannot be fully captured through conventional pairwise comparisons or enrichment-based analyses alone. This challenge will continue to grow with the incorporation of additional biological information, including epigenetic modifications, chromatin accessibility, protein interactions, and single-cell measurements. Consequently, datasets such as those generated in this study, combining well-defined experimental perturbations, longitudinal sampling, and complementary molecular measurements, provide a valuable framework for developing and evaluating artificial intelligence and machine learning approaches capable of integrating heterogeneous biological data across spatial and temporal scales. Such approaches may help identify emergent regulatory relationships, model changes in genome organization, and generate experimentally testable hypotheses that distinguish how viruses exploit existing host chromatin organization from how they actively reshape genome architecture and transcriptional regulation.

Taken together, our analyses demonstrate remodeling of host chromatin architecture during HCoV-229E infection and establish significant relationships among genome organization, structural protein occupancy, and transcriptional regulation. By integrating multiomics information, including chromatin conformation, protein profiling, and transcriptomic analyses across time, this study provides a multiscale view of how coronavirus infection reshapes the host genome. Importantly, CTCF, RAD21, and LMNB1 exhibit distinct relationships with both chromatin organization and gene expression, suggesting that infection may alter established canonical regulatory relationships while retaining aspects of their underlying structural functions. More broadly, our findings suggest that chromatin architecture is an underexplored layer of host-pathogen biology that contains complementary, and possibly predictive, information regarding cellular responses to infection beyond that captured by gene expression alone. Understanding these relationships may provide new opportunities to investigate the regulatory mechanisms underlying viral pathogenesis and identify potential targets for therapeutic intervention.

## Methods

### MRC-5 cell culture

MRC-5 human lung fibroblast cells (ATCC, CCL-171) were cultured in E-10% Culture Medium consisting of Eagle’s Minimum Essential Medium (EMEM; ATCC, 30-2003) containing 2 mM L-glutamine, 1 mM sodium pyruvate, and 1500 mg/L sodium bicarbonate, supplemented with 10% (v/v) filter-sterilized fetal bovine serum (FBS; ATCC, 30-2020). Cells were maintained at 37 °C, 95% relative humidity, and 5% CO₂. Aliquots of MRC-5 cells were cryopreserved in ice-cold EMEM supplemented with 25% (v/v) FBS and 5% (v/v) dimethyl sulfoxide (DMSO; ATCC, 4-X). For infection experiments, cryopreserved cells were thawed and expanded prior to seeding into 175-cm² tissue-culture flasks at 3.5 × 10⁶ cells per flask. Cells were incubated for 6 days at 37 °C, reaching approximately 7.0 × 10⁶ cells per flask at the time of infection.

### HCoV-229E propagation and validation

As previously described, human coronavirus 229E (HCoV-229E; ATCC VR-740, Lot 70053995) was propagated in MRC-5 cells to generate sufficient virus for the large-scale infection experiments [^20^]. MRC-5 cells were seeded in 175-cm² tissue-culture flasks at 5.0 × 10⁶ cells per flask and infected at a multiplicity of infection (MOI) of 1.0 with HCoV-229E diluted in E-2% Infection Medium (EMEM supplemented with 2% [v/v] filter-sterilized FBS). Cells were exposed to viral inoculum for 1 h at 37 °C, followed by addition of E-2% Infection Medium and further incubation at 37 °C. After 3 days, when severe cytopathic effects were evident across the cultures, virus-containing supernatants were collected (∼100 mL total), centrifuged at 4000 × g for 10 min at 4 °C to remove cellular debris, and filtered through a 0.22-µm PES membrane (Millipore, S2GPT05RE). The propagated virus stock was aliquoted and stored at −80 °C. The resulting HCoV-229E stock was validated by titration and infection of MRC-5 cells prior to use in the large-scale infection experiments.

### HCoV-229E infection and sample collection

Three independent infection experiments were performed. For infection, HCoV-229E inoculum was prepared immediately before use from the same propagated virus stock in E-2% Infection Medium. MRC-5 cultures were infected at an MOI of 4.0 of viral inoculum for 1 h at 37 °C, followed by addition of E-2% Infection Medium and further incubation at 37 °C until collection at 24 or 48 hours post infection (HPI). Mock-infected cultures underwent the same procedure using E-2% Infection Medium without virus and were collected at the same time points. For each experiment, 2 mock-infected and 4 viral-infected flasks were generated for each time point. During harvest, cells were washed with 1× PBS, detached with StemPro Accutase for 25 minutes at 37°C, resuspended in E-10% Culture Medium, and counted using a Countess automated cell counter. Cells from flasks within the same biological replicate, inoculation, and time point were pooled before being divided into aliquots for downstream molecular assays. Mock-infected and viral-infected biological replicates 1 and 2 at 24 and 48 HPI were used for Hi-C analysis, while biological replicates 1, 2, and 3 were used for RNA-seq and CUT&Tag analyses.

### Hi-C library preparation

For 3D chromatin conformation assays (Hi-C), 10^6^ cells per biological replicate (n = 2), per time point (24 and 48 HPI), and per condition (mock versus infected), for a total of 8 libraries, were processed as previously described [^9,40^]. Briefly, cells were crosslinked with 37% (w/v) formaldehyde containing 10–15% (v/v) methanol (Sigma, Cat. #252549), treated with 200 mM glycine (Sigma, Cat. #G8790) and snap frozen. Crosslinked cells were processed into Hi-C libraries per the Arima Hi-C Kit manual (Cat. #A160134), the Arima-Hi-C Library Preparation user guide (Cat. # A160141), and the Accel-NGS® 2S Plus DNA Library Kit (IDT, Cat. #10009877). Libraries were sequenced on an Illumina NextSeq 2000 (PE 2 × 150 bp) at the LANL Genome Center.

### CUT&Tag library preparation

Cleavage Under Targets and Tagmentation (CUT&Tag [^49^]) libraries were generated for CTCF, RAD21, and lamin B1 (LMNB1) in mock-infected and HCoV-229E-infected MRC-5 cells at 24 and 48 HPI utilizing the Cell Signaling CUT&Tag kit (Cat. # 72255s) per the manufacturer’s instructions. For each treatment and time point, three biological replicates, each containing 4 × 10⁵ cryopreserved, unfixed cells, were thawed on ice, with resuspension in ice-cold *E-10% Culture Medium* containing 1X HALT Protease Inhibitor Cocktail (Invitrogen, #78430). Cells were pelleted via centrifugation (3 min, 600*g*) and washed with cell signaling complete wash buffer to remove residual cryopreservation buffer. Cells were permeabilized and immobilized on activated Concanavalin A-coated paramagnetic beads and incubated with primary antibodies against CTCF (Millipore, Cat. #07-729, 2 µg), RAD21 (Genetex, Cat. #GTX106012, 2 µg), or LMNB1 (Abcam, Cat. #AB16048, 2 µg) at 4 °C overnight (16 hr). The included goat anti-rabbit antibody was used for all targets with a 30-minute secondary incubation. Tagmentation was performed using the included pAG-Tn5 preloaded with adapters, with 1-hr incubation at 37°C, followed by overnight (16 hr) Proteinase K digestion at 58°C. DNA cleanup was performed using the included silica columns. Library yields were insufficient for quantification via TapeStation or Qubit, a known limitation of CUT&Tag for non-histone targets highlighted in the manufacture’s protocol. As such, libraries were quantified using the Illumina/Universal Library Quantification kit (KAPA Biosystems Cat. #KK4828) and subsequently normalized, pooled, and sequenced on an Illumina NextSeq 2000 to generate paired-end 150-bp reads.

### RNA sequencing library preparation

Bulk RNA-seq was performed on samples from three biological replicates of mock-infected and HCoV229E infected cells collected at 24 and 48 HPI (12 libraries). Cells were washed in 10 mL ice-cold 1X HBSS (Gibco, Cat. #14025092) and lysed in 350 µL ice-cold RULT Buffer containing 1% (v/v) b-mercaptoethanol (Sigma, Cat. #63689). Total RNA was extracted using the RNeasy UCP Micro Kit protocol kit (Qiagen, Cat. #73934) with DNA depletion using DNase I, as previously described [^40^]. RNA concentration and quality were assessed using the Qubit RNA HS Assay Kit (Thermo Scientific, Cat. #Q32855) and Bioanalyzer RNA 6000 Assay (Agilent, Cat. #5067-1511). Ribosomal RNA was depleted using the Ribo-Zero Plus rRNA Depletion Kit (Illumina, Cat. #20037135). Libraries were prepared as previously described and sequenced on an Illumina NextSeq 2000 (PE 2 × 150 bp) at the LANL Genome Center [^9^].

### Paired-end sequenced read processing

Paired-end fastq files generated from Illumina sequencing for all assay modalities (Hi-C, CUT&Tag, and RNA-seq) were processed using our SLUR(M)-py pipeline with default settings [^28^]. The telomere-to-telomere (T2T) human reference genome and annotation were used in processing [^50^]. Across all assays, duplicate read pairs were removed and a minimum mapping quality score of 30 was imposed across all read pairs (as stated in default SLUR(M)-py settings) [^28^]. Additionally, multimapping reads (reads mapping to more than one genomic loci) were removed (again by default). Finally, reads mapping to the mitochondrial DNA sequence were also removed.

To generate profiles from CUT&Tag assays for CTCF, RAD21, and LMNB1 proteins, contiguous, 10 kb genomic bins were used to count associated, valid DNA sequences fragments mapped to the human reference genome. These bin counts were used to calculate pairwise coefficients of determination (R^2^) using previously described methods which served as a measure of reproducibly [^51^]. MACS3 was called within SLUR(M)-py to identify loci with enriched read mapping profiles across replicates [^28,52,53^]. After identifying significant peaks per sample, protocols in SLUR(M)-py were used to calculate the fraction of valid mapped sequencing fragments within peaks (i.e. FRiP scores) to assess signal to noise ratios. Across replicates, per protein (CTCF, RAD21, and LMNB1), per time-point (24 and 48 HPI), peaks were processed with ChIP-R to identify reproducible peaks. A peak location was defined as reproducible if it appeared in at least two of the three replicates (for each of the assayed proteins and time points). The sets of reproducible peaks were further processed in python to identify overlapping peaks across all samples and assays to generate a consensus peak list. Peaks were considered overlapping if their borders touched by at least one base pair. With this consensus peak set, further python scripting was used to recalculate the mapped sequenced fragments within each consensus peak, across all replicates and samples. The overlap between combined, reproducible consensus peaks and annotated genomic features (from the T2T reference genome) was also calculated in python. For each of the consensus peaks, this analysis identified the overlapping genomic feature (TSS, TES, exon, or intron) or nearest gene associated with each peak. If the middle of a peak was located within 500 bp of a gene’s TSS it was considered associated with that TSS and gene.

From CUT&Tag assays of LMNB1, we defined LMNB1 associated domains (LADs) by grouping neighboring peaks from the consensus, replicated peak set across the infection time course. Specifically, across mock and 229E-infected samples, neighboring groups of LMNB1 peaks within a 100 kb were congregated into a LAD; this resolution and strategy were determined after visual inspection of LMNB1 peaks in the Integrative Genome Viewer [^54^]. Across the genome this generated roughly 15,614 LADs with a mean width of approximately 165 kb.

After processing, alignment, and filtering with SLUR(M)-py, the mapped paired-end sequenced read profiles from RNA-seq samples were further processed to calculate total fragment counts across genes annotated within the T2T human reference genome. With pandas and numpy packages in python, per gene, the locations of sequenced fragments that overlapped gene boundaries were counted. Unmapped RNA-seq reads were further processed, remapping these initially unassigned fragments to the HCoV-229E contig (taken from NCBI [^55^]) to account for any sequenced HCoV-229E RNA generated from the viral infection.

### Chromatin loop calling

Chromatin loops were identified from Hi-C maps (individually across all samples) using the original HiCCUPs algorithm from Juicer tools (.jar file version 1.22.01) [^56^]. Per sample, this analysis was conducted at genomic resolutions of 5, 10, and 25 kb, setting the “-m” argument to 300, and processing on KR scaled and corrected contact counts (“-k KR”). The argument “--ignore-sparsity” was also passed to the calls of the HiCCUPs software. From each of the Hi-C samples, the loop locations were brought into python to combine loops across replicates and to identify unique loops across all samples. Pythonic scripting, built on pandas, numpy, and the Hi-C-Toolkit [57] was used to calculate the number of raw Hi-C contacts (from Hi-C maps) within this collapsed set of called chromatin loops across all samples.

### Chromatin compartment screening, selection, scaling, assignment and analysis

Across Hi-C samples, chromatin compartment scores were calculated independently for each chromosome from 100 kb resolution Hi-C contact matrices using a custom Python workflow implemented with Hi-C-Toolkit [^57^]. Specifically, Hi-C contact matrices were KR-balanced and converted to chromosome-specific observed/expected matrices to account for genomic distance-dependent contact decay. Pearson correlation matrices were then calculated from the observed/expected matrices (transmuted into bin-by-bin, row versus column), where *bin_x_(a,b) = bin_y_(a,b)* was removed, followed by eigendecomposition. The four leading eigenvectors were retained as candidate chromatin compartment profiles for each chromosome and sample.

The eigenvector capturing the A/B compartmentalization is not necessarily the first principal component and its sign can be arbitrary. As such, compartment-associated eigenvectors were selected and oriented using independent genomic and functional annotations [^58,59^]. The GC content was calculated from the T2T human reference genome across matched 100 kb genomic bins. RNA-seq expression and RAD21 CUT&Tag occupancy were summarized across the same genomic bins. For each chromosome and sample, the four candidate eigenvectors were compared with the GC-content, RNA-seq, and RAD21 profiles (every 100 kb) using the Pearson’s *R*. Candidate eigenvectors were oriented such that positive values correlated with features associated with transcriptionally active chromatin and therefore represented the active A chromatin compartment.

To maintain consistent compartment profiles across samples, candidate eigenvectors were additionally compared across matched genomic bins using pairwise correlations. The same underlying chromatin compartment pattern may occur at different eigenvector ranks among samples; therefore, candidate eigenvectors were matched across samples by maximizing the absolute correlation of their chromosome-wide profiles across samples. The final eigenvector selection for each chromosome and sample had the strongest agreement with the orthogonal independent biological anchor data, maximal reproducibility across samples, and minimal correlation with linear chromosome position (a simple vector representing linear, chromosome coordinates, left to right). Thus, the selected compartment profile could correspond to different nominal eigenvector ranks (such as PC_1_ in one sample and PC_2_ in another) when those components represented the same reproducible chromosome-scale compartment pattern. The final selected compartment assignment was oriented such that positive scores (greater than zero) represented A-like, open chromatin and values at or below zero represented B-like, closed chromatin. Finally, selected compartment scores subsequently quantile normalized across samples to facilitate comparison across the infection time-course [^58^].

### Exploration of 3D chromatin models

For visualization, exploration, comparison, and chromatin modeling, valid Hi-C contacts across samples, replicates, and experimental conditions were randomly down sampled to a common valid, intra-chromosomal contact count of 504,755,000 for each sample. The FAN-C software was used in python for visualization of Hi-C data, including contact and fold-change maps [^60^]. Additionally, the randomly down sampled Hi-C maps were fed into the 4D Genome Browser Workflow to quickly model chromosome in 3D and to make comparisons between mock and 229E infected samples between replicates at 24 and 48 HPI [^10^]. With these initial explorative models, we observed the largest difference between mock and 229E infected samples at 48 HPI, and restricted additional 3D modeling and visualizations to this time point.

All 3D simulations were performed using the LAMMPS software [^61^]. Briefly, a chromosome was represented as a random polymer structure (i.e., a sequence of beads generated by a self-avoiding random walk), as previously described [^62^]). The number of beads were calculated as: *N = chromosome length (bp) / resolution (bp)*; here a resolution of 100 kb was utilized. Harmonic constraints were added to pairs of beads, whose corresponding chromosome regions were found to have at least ten valid intra-chromosomal Hi-C contacts. Covalent contacts between consecutive beads in the polymer chain were modeled using the Finite Extensible Non-Elastic (FENE) potential as described previously [^62^]. All simulations were initiated with energy minimization using the Conjugate Gradient Algorithm [^63^], followed by equilibration for 10^6^ timesteps (totaling 10^-9^ seconds) in the NVT (canonical) ensemble. Equilibrated systems were transitioned to production molecular dynamics runs for 10^6^ timesteps (a total of 10^-9^ seconds) in the NVE (microcanonical) ensemble. Simulation convergence was verified by subsampling of the last two 0.5 x 10^3^ timestep chunks from the production run. Representative LAMMPS control parameters are provided in the supplemental material (*example_parameters.input*). The structure files generated from the converged simulation, representing the 3D coordinates of 100 kb chromatin regions, where used in visualizations generated using both PyVista and ParaView 6.2 [^64,65^].

### 3D chromatin visualization using ParaView

For each chromosome, 3D structures were processed separately for each infection condition (mock or HCoV-229E) at 48 HPI using the first replicate set of 3D models from Hi-C data. Ordered genomic coordinates were connected using a parametric cubic spline and resampled at ten times the resolution of the original structure, producing a smooth chromatin path suitable for interactive visualization. Centromere boundaries and CUT&Tag measurements for CTCF, RAD21, and LMNB1—including peak magnitudes, fold changes, and *p*-values—were mapped onto the resampled structures using base-pair position as the common reference coordinate. Centromere positions were encoded as −1, 0, or +1 for the *p*-arm, centromere, and *q*-arm, respectively. For each protein-associated interval, the measured value was assigned to the interval midpoint, with zero-valued anchors added at its start and end to prevent interpolation into unannotated regions. Replicate signal values were averaged before mapping, and missing continuous values were linearly interpolated between the nearest flanking genomic coordinates using Python and pandas. The resulting coordinates and annotations were converted to VTK PolyData, with the chromosome represented as an ordered polyline and genomic measurements stored as point-data arrays.

Mock-infected and HCoV-229E-infected structures were rigidly aligned using corresponding points from the original structure files. Coordinate centroids were aligned to remove translational differences, and the optimal rotational alignment was calculated by singular-value decomposition following the Kabsch algorithm [^66^]. Aligned structures were displayed in adjacent, camera-linked views in ParaView 6.2 [^65^], allowing consistent rotation, zooming, and panning during comparison. For visualization, the 3D path of chromatin was rendered as a tube, with the *p-* and *q*-arms displayed in light and medium gray, respectively, for chromosome 6. The centromeric segment was hidden because its reconstructed coordinates were not directly constrained by the experimental data. Protein occupancy was represented as a three-dimensional volumetric field generated by summing Gaussian kernels centered along the chromatin path, with amplitudes proportional to the corresponding peak magnitudes [^29^]. Regions of elevated spatial signal were visualized through semitransparent isosurfaces of the resulting density field, revealing protein-signal accumulations produced by chromatin folding.

### Parametric count modeling and differential expression analysis of RNA-seq

Raw gene-level RNA-seq counts were analyzed in Python using PyDESeq2 [^67^]. Genes with insufficient read support within groups and variation in expression across samples were removed prior to model fitting using the predefined count-filtering criterion of a median of ten reads (within at least one treatment group) and a standard deviation greater than or equal to one across all samples. Differential expression is modeled as a function of infection condition, time point, and their interaction, with mock-infected samples at 24 HPI as the reference [^9,40^]. Linear contrasts were used to evaluate the effects of HCoV-229E infection at 24 and 48 HPI within mock and virus-infected samples, and the infection-by-time interaction. Statistical significance was determined using Wald tests with Benjamini–Hochberg correction for multiple testing. Genes were considered significantly differentially expressed with an adjusted *p*-value < 0.05 and the absolute fold-change greater than or equal to one (i.e. **|**log₂FC| ≥ 1). To characterized temporal responses to infection, genes were classified according to the significance of infection effects at 24 and 48 HPI. Genes with significant interaction were classified as *interaction* genes, regardless of whether either individual timepoint contrast was also significant. Among genes without a significant interaction, genes differentially expressed at both time points were classified as *persistent*, while genes with significant differential expression only at 24 HPI or only 48 HPI were classified as *early* or *late*, respectively. Genes that did not satisfy any of these criteria were classified as *nonsignificant*.

For visualization, normalized counts were log₂-transformed after the addition of a pseudocount and standardized on a per-gene basis. Representative genes from each category were selected according to the magnitude of the corresponding infection or interaction effect: the 24-hour infection fold-change (log_2_) for early genes, the 48-hour infection fold-change for late genes, the maximum absolute infection fold-change across both time points for stable genes, and the absolute interaction fold-change for interaction genes.

### Differential peak analysis across CUT&Tag profiles

For each target protein (CTCF, RAD21, and LMNB1) differential CUT&Tag signals were evaluated across consensus genomic peaks using peak-by-sample count matrices. Mapped DNA fragment counts overlapping each consensus peak were quantified for individual samples, and peaks with insufficient signal were removed using the predefined count-filtering criterion of a median of ten reads (within at least one treatment group) and a standard deviation greater than or equal to one across all samples. For each protein, the resulting peak-count matrix was analyzed using PyDESeq2 with the same infection-by-time model, statistical thresholds, and comparisons described above for RNA-seq [^9,40^]. Additionally, differentially occupied peaks were classified as persistent, early, late, interaction, or nonsignificant, using the same temporal-response criteria applied to differentially expressed genes.

### Distance-based parametric count modeling for Hi-C differential analysis

Differential chromatin interactions were identified at 100-kb resolution using negative binomial generalized linear models (NB-GLMs), following established approaches for differential Hi-C analysis [^68^]. Per sample, Hi-C contact counts were calculated every 100 kb across chromosome and normalized using positive-count-based size factors, and interaction-specific dispersions were estimated and moderated toward a parametric mean-dispersion trend using PyDESeq2 [^67^]. To account for genomic distance-dependent contact decay, B-splines were independently fitted for each sample to log-transformed expected contact frequencies as a function of log10 genomic distance. The resulting sample-specific distance expectations were incorporated as offsets in the NB-GLM, while inter-chromosomal interactions were modeled separately using chromosome-pair-specific background expectations. Differential interactions were evaluated using Wald tests, and *p*-values were adjusted using the Benjamini–Hochberg false discovery rate procedure [^69^]. Log_2_ fold-change estimates were subsequently moderated using Bayesian shrinkage with a heavy-tailed prior distribution [^70^]. Interactions with adjusted *p*-values below 0.05 and an absolute shrunken log_2_ fold-change of at least 0.5 were considered significantly differential.

### Overlap analysis, independence testing, and permutation analysis

For independence testing between changes in chromatin compartment assignments and differential gene expression data, the average chromatin compartment scores (from quantile normalized, oriented compartment scores) across mock and 229E infected replicates were calculated across the time-course (taking the average of replicate compartments every 100 kb at both 24 and 48 HPI). The sign of this average score was used to assign compartment state every 100 kb, with greater than zero values representing the A: open state and values less than or equal to zero assigned as B: closed. The location of gene’s TSS was used to anchor each gene to a chromatin compartment (i.e. overlap). For each 100 kb compartment, the change in compartment state between mock and 229E infected samples was synthesized into four categories of A-to-A, B-to-B, B-to-A and A-to -B. The A-to-A and B-to-B represent compartments that are unchanged due to 229E infection while the B-to-A or A-to-B represent compartments shifting from closed to open and open to closed chromatin states post infection. These four labels were used as summary chromosome compartment categories and to describe the shift in chromatin compartment state post 229E infection.

From differential analysis, each gene was labeled as up-regulated, down-regulated, or invariant. This set of three of gene expression labels and the chromosome compartment categories were used to calculate an observed chi-squared statistic. For statical significance testing, a null chi-squared distribution was calculated by permuting the gene expression assignments relative to the compartment change category ten thousand times, per chromosome. The observed chi-squared statistic was compared to the null distribution to calculate a *p*-value; counting the number of permuted chi-squared statistics greater than or equal to the observed statistic, divided by ten thousand. A *p*-value < 0.05 was considered statistically significant.

For independence testing between chromatin compartment transitions and dynamics of the structural proteins, CTCF, RAD21, and LMNB1, differential intensity of peak occupancy were given trinary labels as gain, loss, or invariant. Separately, per protein (CTCF, RAD21, and LMNB1) each peak from differential analysis were assigned to a chromatin compartment location (as 100 kb bins) based on the overlapping location of the peak midpoint. The trinary labels of peak intensity and chromosome compartment categories were used to calculate an observed chi-squared statistic. Exactly like independence testing between RNA-seq and chromatin compartment change (described above), a null distribution of chi-squared independence was calculated via permutation (with 10,000 permutations) and used to calculate the *p*-values separately for each protein.

Null distributions of independence were also calculated between gene expression patterns and the differential occupancy scores of proteins CTCF, RAD21, and LMNB1 at peaks overlapping TSS. The units of exchangeability (genes) were restricted by chromosome across permutations. A significance threshold of *p*-value < 0.05 was similarly used to reject the null hypothesis of independence. Similarly, changes in chromatin loop strength were also tested for independency, separately, with the differential occupancy scores of the nearest CTCF, RAD21, or LMNB1 peak and nearest differential expressed gene by TSS. Ten thousand permutations were used to establish each of the null distributions.

### Calculating LMNB1 associated domains

Lamin-B1 associated domains (LADs) were established via density analysis of reproducible LMNB1 associated peaks across the infection time course. Specifically, LMNB1 peaks (identified via MACS3 from our SLUR(M)-py pipeline) that neighbored each other within 100 kb were merged (from left or right) per chromosome, genome-wide via python scripting. The threshold of 100 kb was chosen after visual inspection of peak locations along chromosomes and comparison of the absolute linear distance between LMNB1 peaks per infection time-point. Regions with a singular LMNB1 peak were not counted as LADs. After joining LMNB1 peaks within 100 kb of each other, this processing generated 15,614 LADs with a mean width of ∼165 kb across samples. The average size of the LADs was (approximately) 221 and 167 kb for mock infected samples at 24 and 48 HPI (respectively) and 131 and 120 kb at 24 and 48 HPI for 229E infected samples (respectively). The median number of LMNB1 peaks within LADs was 4 and 5 for mock infected samples at 24 and 48 HPI and 3 for 229E infected samples at (both) 24 and 48 HPI. The position of each gene was overlapped with LADs across the time course. Exactly like chromatin compartment overlap analysis (described above), genes were evaluated for shift in and out of a LAD domain across the infection time-course and permuted tested of non-independences between changes in gene expression and LAD domain association were similarly conducted.

## Data Availability

The raw paired-end sequencing reads from multi-omic experiments are stored on NCBI’s sequence read archive with under BioProject PRJNA1522766, with accession numbers SAMN62905818— SAMN62905853 for sequenced reads from CUT&Tag assays, SAMN62905854— SAMN62905861 for sequenced reads from Hi-C experiments, and SAMN62905862— SAMN62905873 for read pairs from RNA-seq. Python code used to generate figures featured in this manuscript and conduct statistical analyzes are available upon request and hosted on GitHub, at: https://github.com/SLUR-m-Py/MRC5_Cov229E_Host_Pathogen_Interaction

## Supplementary Material: Figures

**Sup. Figure 1:**
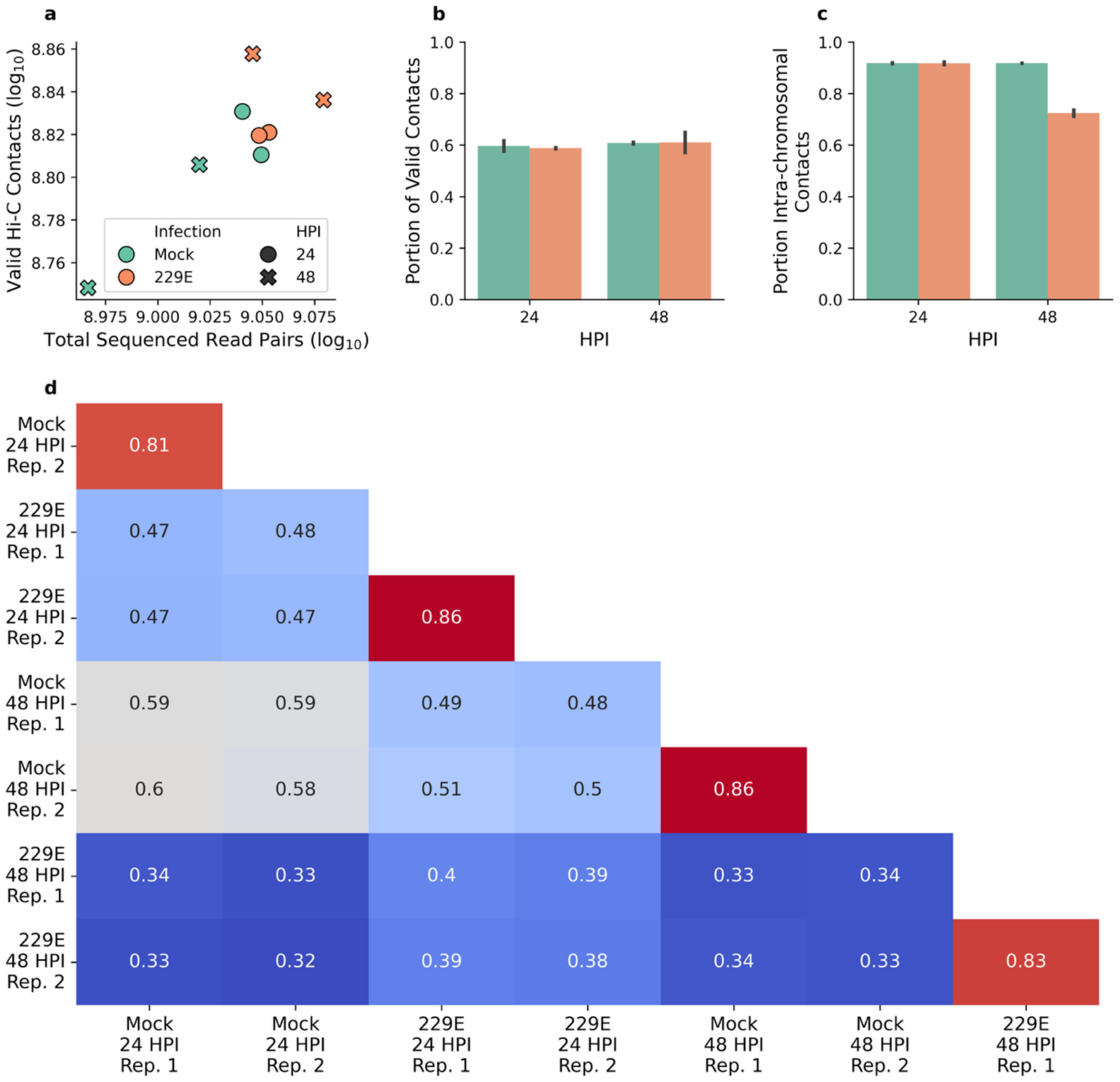
Hi-C library size, valid contact counts, and reproducibility. **a**) The number of valid Hi-C contacts after processing (y-axis, log_10_ scale) as a function of the total sequenced read pairs (log_10_ scale, x-axis). Teal and orange colors depict mock and 229E infected replicates while x’s and o’s denote samples taken at 24 and 48 HPI, respectively. **b**) The mean portion of valid Hi-C contacts (y-axis) across replicates per infection time-points (x-axis). Teal and orange bars depict mock and 229E infected samples, black vertical lines show values of individual replicates. **c**) The portion of valid Hi-C contacts mapping within each chromosome. **d**) Spector reproducibility scores between samples (x- and y-axis). Blue to red colors indicate weak to strong reproducibility between samples; replicates appear on the diagonal having scores above 0.8 indicating strong reproducibility across replicates.

**Sup. Figure 2:**
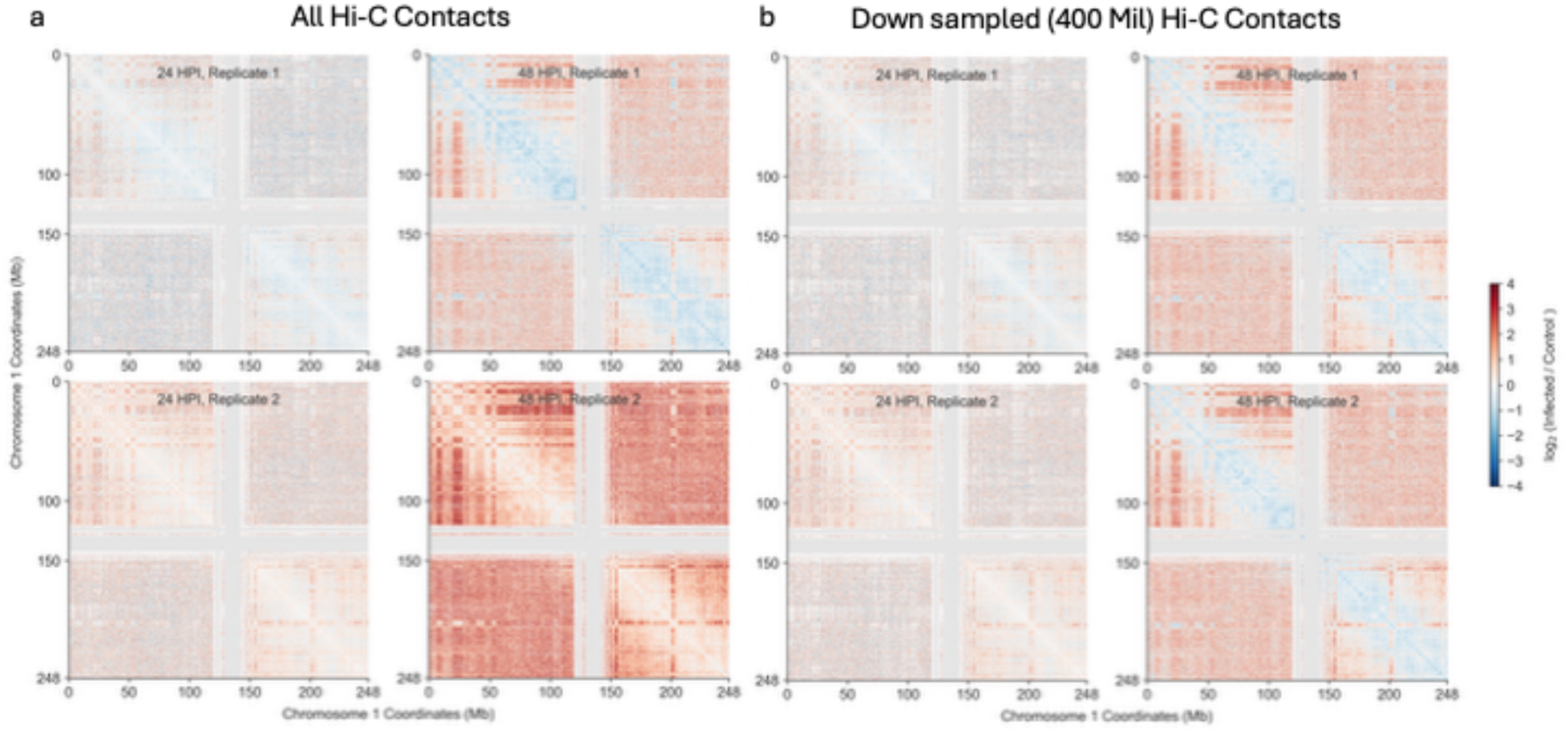
Effect of down sampling on visual bias in fold-change. **a)** The fold-change from full Hi-C maps of chromosome 1 across replicate pairs (rows) between mock and 229E infected samples at 24 and 48 HPI (first and second columns, respectively). Darker red colors show regions at 250 kb resolution increasing in contact frequency while bluer regions show those decreasing. **b)** Same as in (a), but from replicate Hi-C maps subsampled to 400 million intra-chromosomal contacts.

**Sup. Figure 3:**
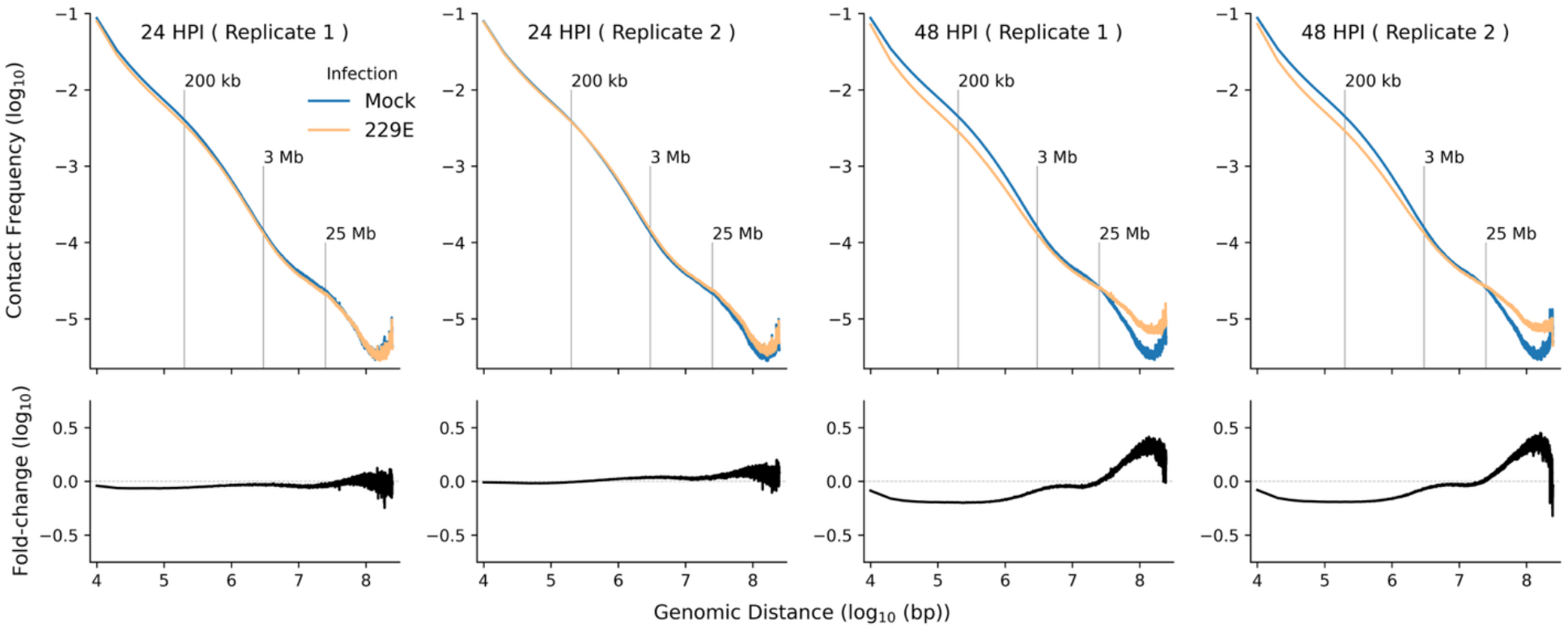
Genome-wide, distance decay profiles by replicate pairs across the infection time course (panels, left to right). Blue and tan colors depict the distance decay from paired Mock (blue) and 229E infected (tan) samples. Bottom panels display the fold-change (log_10_) in distance decay as a function of genomic distance (x-axis, shared across columns). The largest differences in distance decay are seen in replicates from 48 HPI (last two columns).

**Sup. Figure 4:**
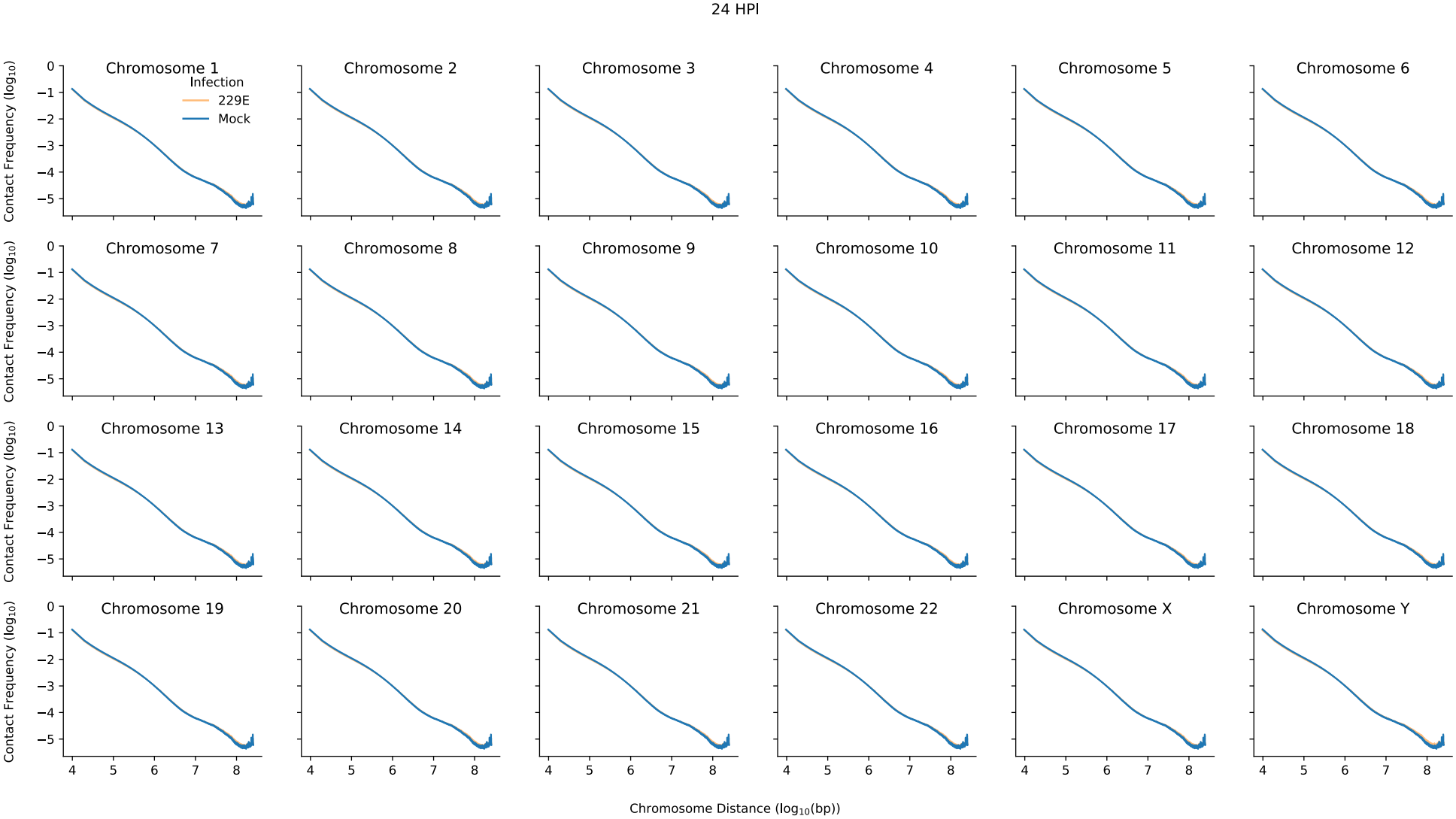
Replicate averaged, distance decay profiles across chromosomes (individual panels) at 24 HPI. Blue and tan colors depict the average distance decay from Mock (blue) and 229E infected (tan) samples.

**Sup. Figure 5:**
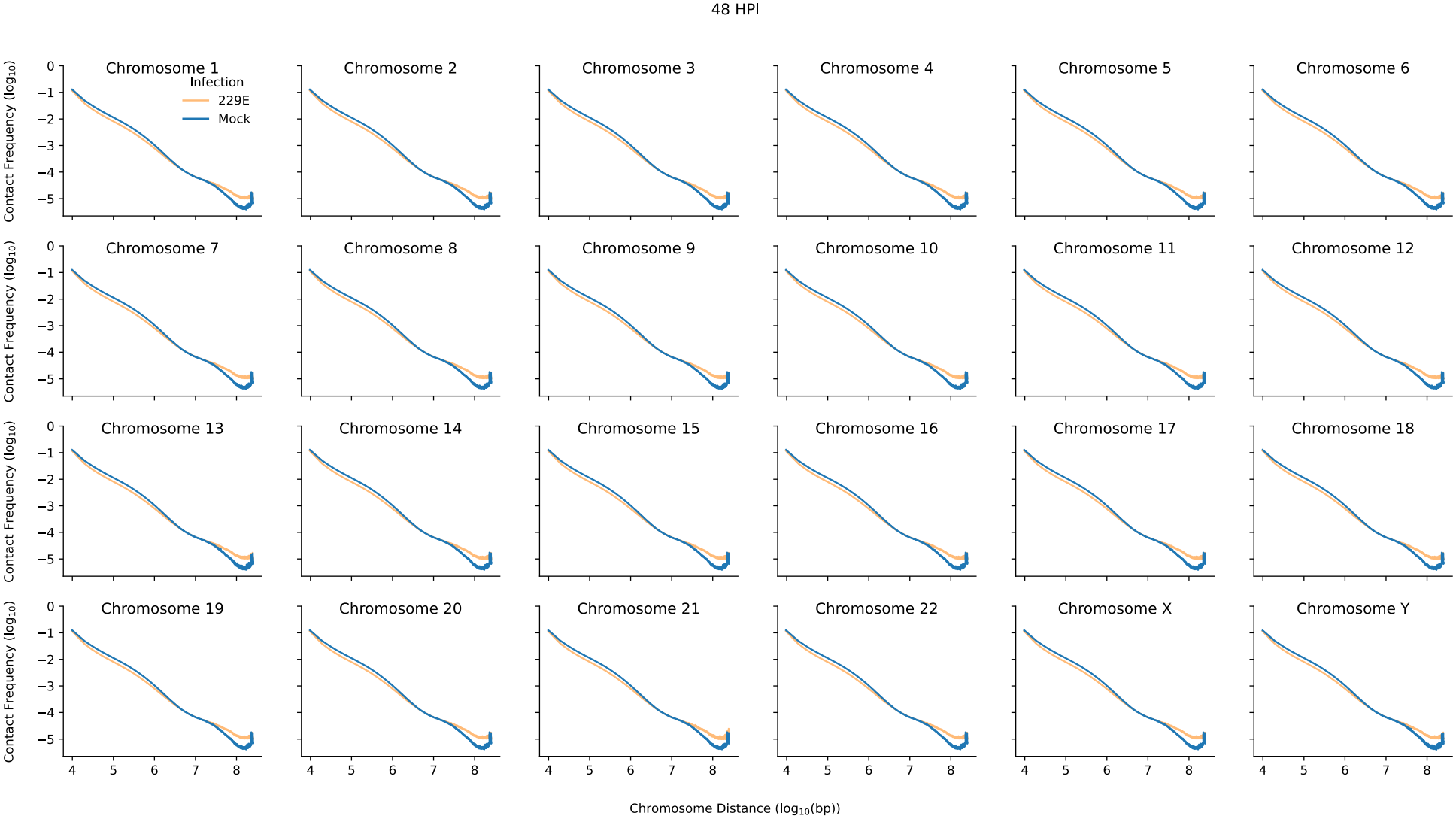
Replicate averaged, distance decay profiles across chromosomes (individual panels) at 48 HPI. Blue and tan colors depict the average distance decay from Mock (blue) and 229E infected (tan) samples.

**Sup. Figure 6:**
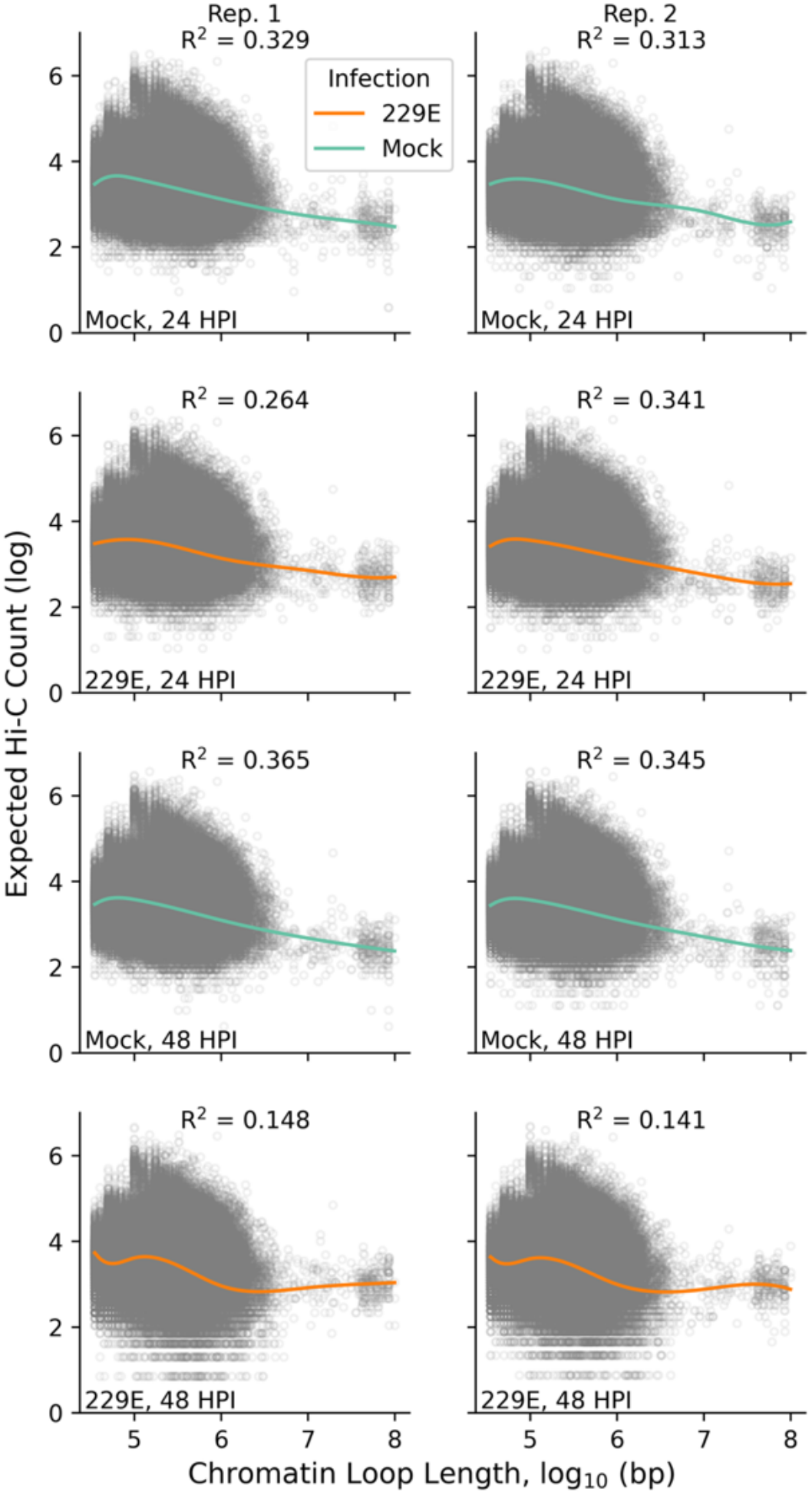
Distance based, chromatin contact, offset modeling of Hi-C contact counts within chromatin loops. Across replicates, (columns) the contact counts within 86,334 called chromatin loops were filtered (by mean and standard deviation across samples) to 81,650 loops. After normalization and variance stabilization, per sample, the expected Hi-C counts (y-axis, grey dots) were calculated by taking the median of Hi-C contact counts within loops, segregating by linear, genomic distance (x-axis). For each sample, across the infection time-course and replicates, a cubic spline was fit to the expect contact counts, modeling these values as a function of genomic distance. An R^2^ value from these models depicts for each sample, the variation explained by genomic distance modeling. Teal and orange colors depict models from mock and 229E infected samples respectively. The first four subplots show modeling of sample counts from 24 HPI while the last four show sample models from data taken at 48 HPI.

**Sup. Figure 7:**
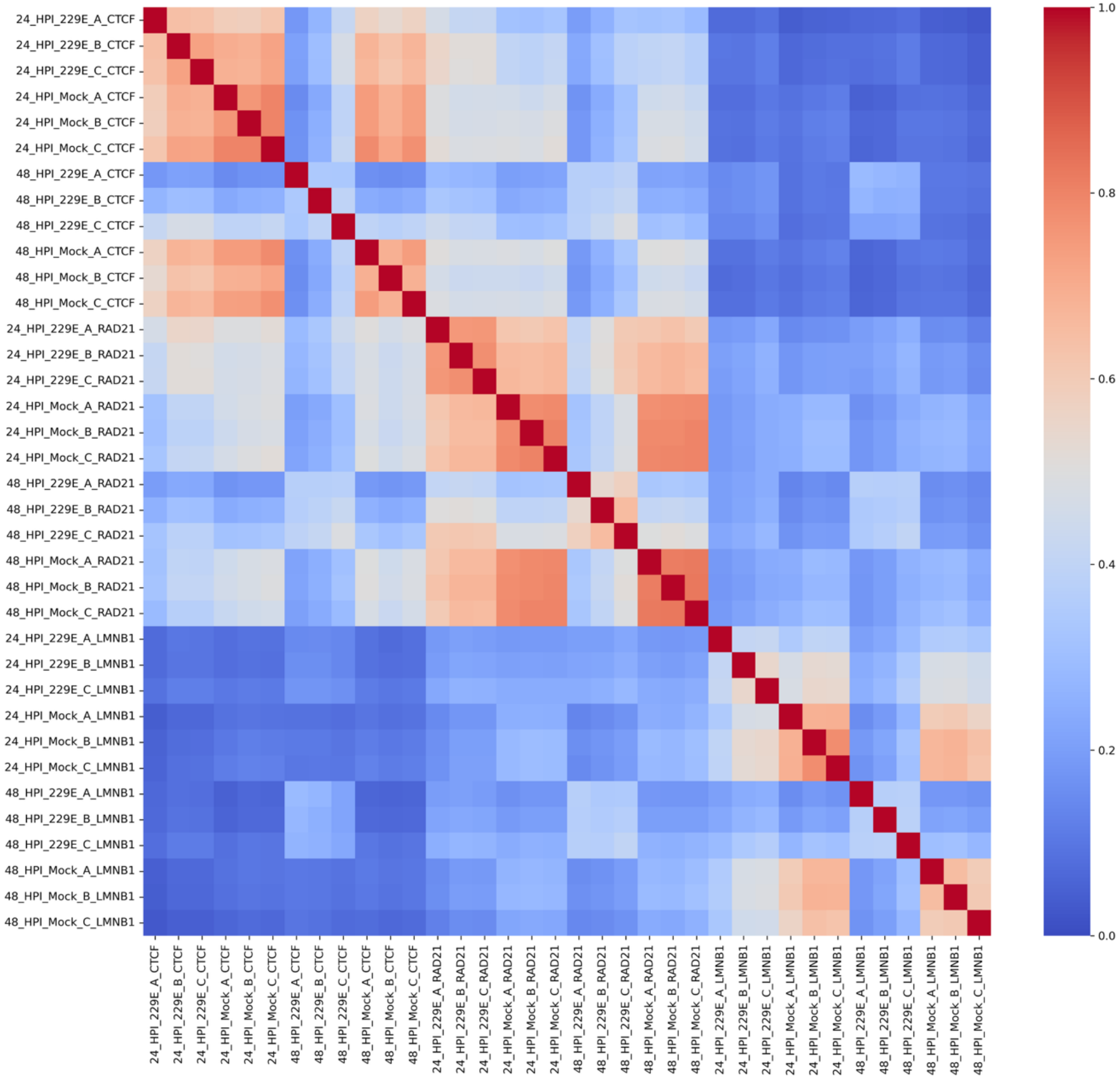
Genome-wide reproducibility scores across CUT&Tag samples. The pair-wise variation explained for CUT&Tag assays of CTCF, RAD21, and LMNB1 across replicates from the infection time course.

**Sup. Figure 8:**
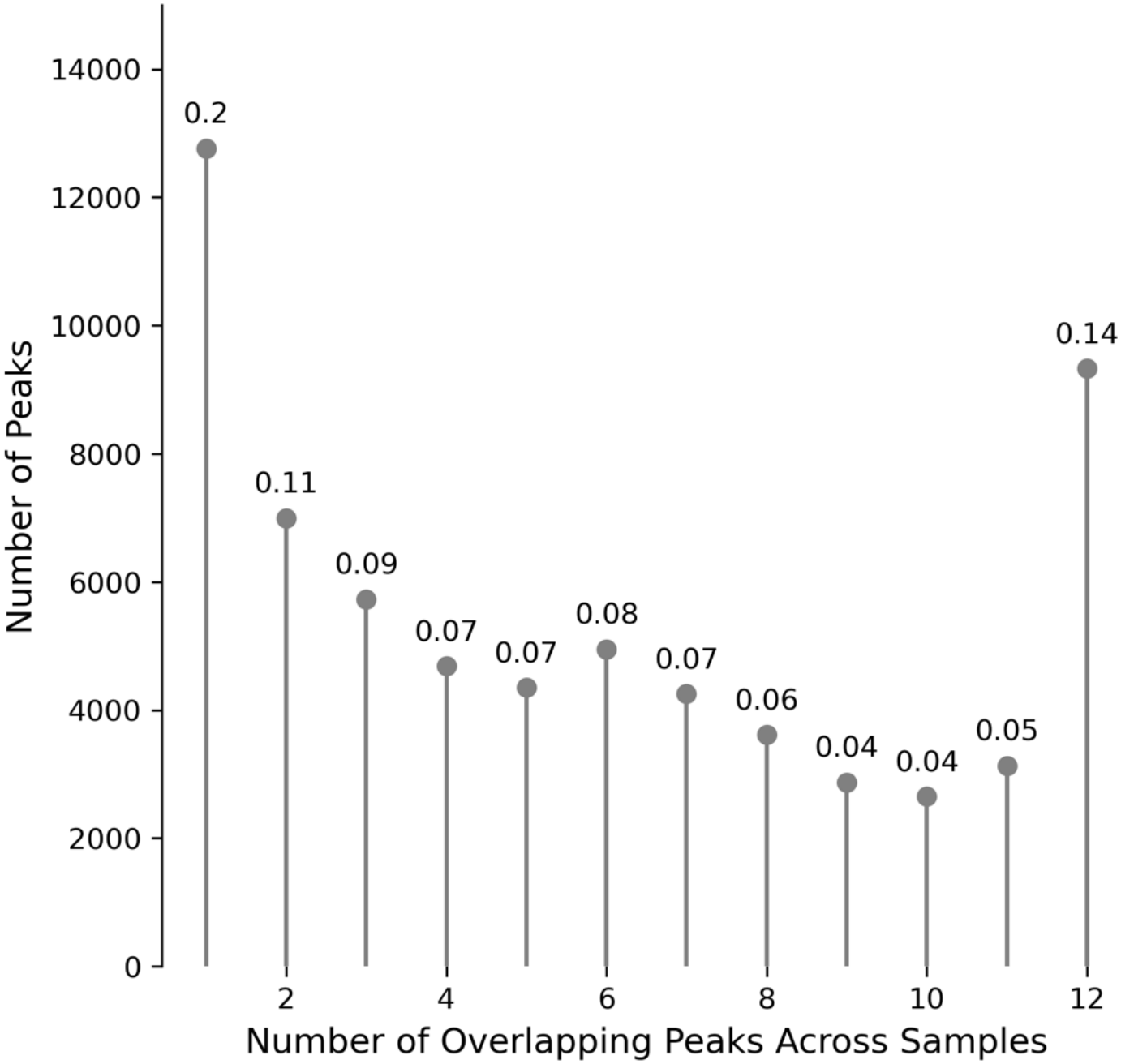
A lollypop plot displaying overlap in structural protein occupancy of called peaks. The x-axis depicts how many CUT&Tag samples share a corresponding peak while the y-axis denotes the number of peaks shared. The overall percentage of the distribution are annotated above each line.

**Sup. Figure 9:**
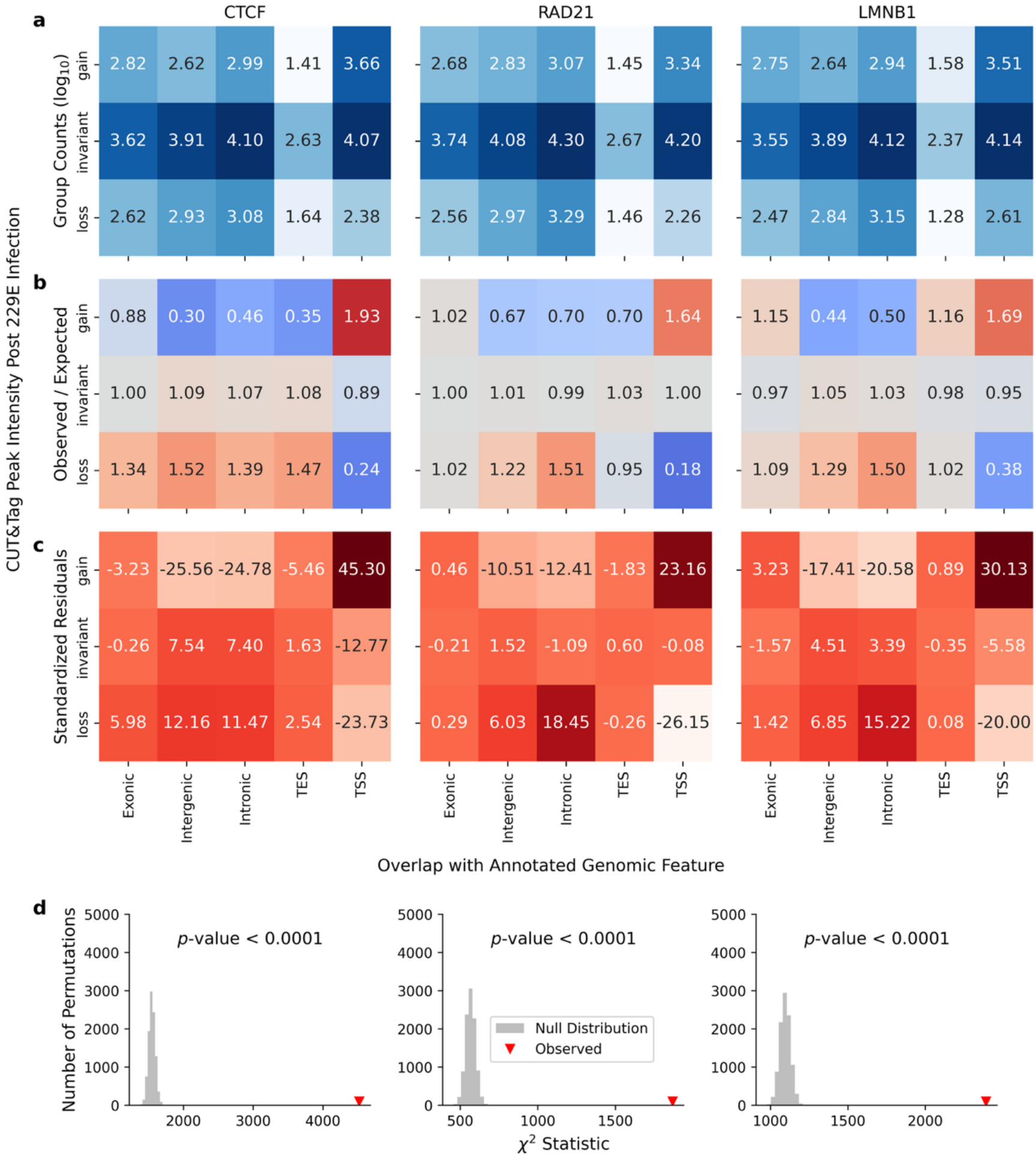
Independence between protein occupancy changes (measured via CUT&Tag peaks) and genomic feature. **a**) White to blue colors show increasing, within group counts (log_10_ scale) of each type of observed overlap between annotated genomic feature (x-axis) and differential protein occupancy (y-axis). **b**) Blue to red color denote enrichment to depletion calculated as the observed overlap between genomic features (x-axis) and the patterns of changing protein occupancy (y-axis). **c**) Standardized residuals of each cell in rows above. Values greater or less than 2 and -2 respectively represent significant standard deviations away from expectation. Columns left to right show the non-independence between changes in peak occupancy and genomic feature (across 229E infection) for CTCF, RAD21, and LMNB1, respectively. **d**) Null distributions generated from 10,000 permuted tests (within genes) of independence (χ^2^ statistic) between observed protein occupancy change (y-axis) and genomic features (x-axis) for CTCF, RAD21, and LMNB1 peaks (left to right, respectively). Red triangles mark the observed χ^2^.

**Sup. Figure 10:**
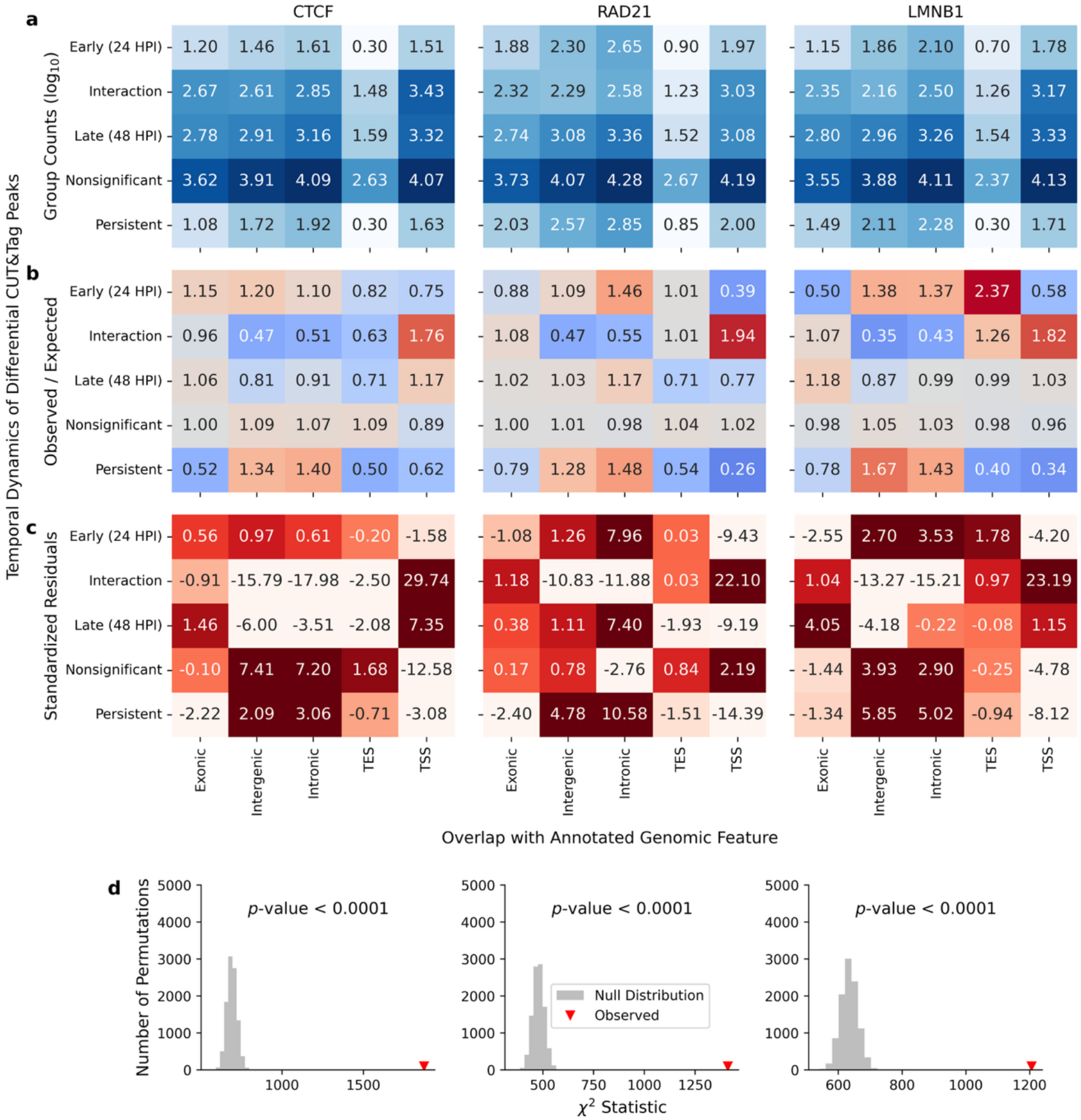
Temporal independence between annotated genomic features and protein occupancy. **a**) White to blue colors show within group counts (log_10_ scale) of each type of observed overlap between annotated genomic feature (x-axis) and temporal pattern of differential protein occupancy across peaks (y-axis). **b**) Blue to red color denote enrichment (greater than one) to depletion (below one) calculated as the observed overlap between genomic features (x-axis) and the temporal patterns of changing peak occupancy (y-axis). **c**) The standardized residuals of each cell in rows above. Values greater or less than 2 and -2 respectively represent significant deviations away from expectation. Columns left to right show the non-independence between changes in the differential timing of protein peak occupancy and genomic feature (across 229E infection) for CTCF, RAD21, and LMNB1. **d**) Null distributions generated from 10,000 permuted tests (within genes) of independence (χ^2^ statistic) between observed temporal protein occupancy changes (y-axis) and genomic features (x-axis) for CTCF, RAD21, and LMNB1 peaks (left to right, respectively). Red triangles mark the observed χ^2^ statistic.

**Sup. Figure 11:**
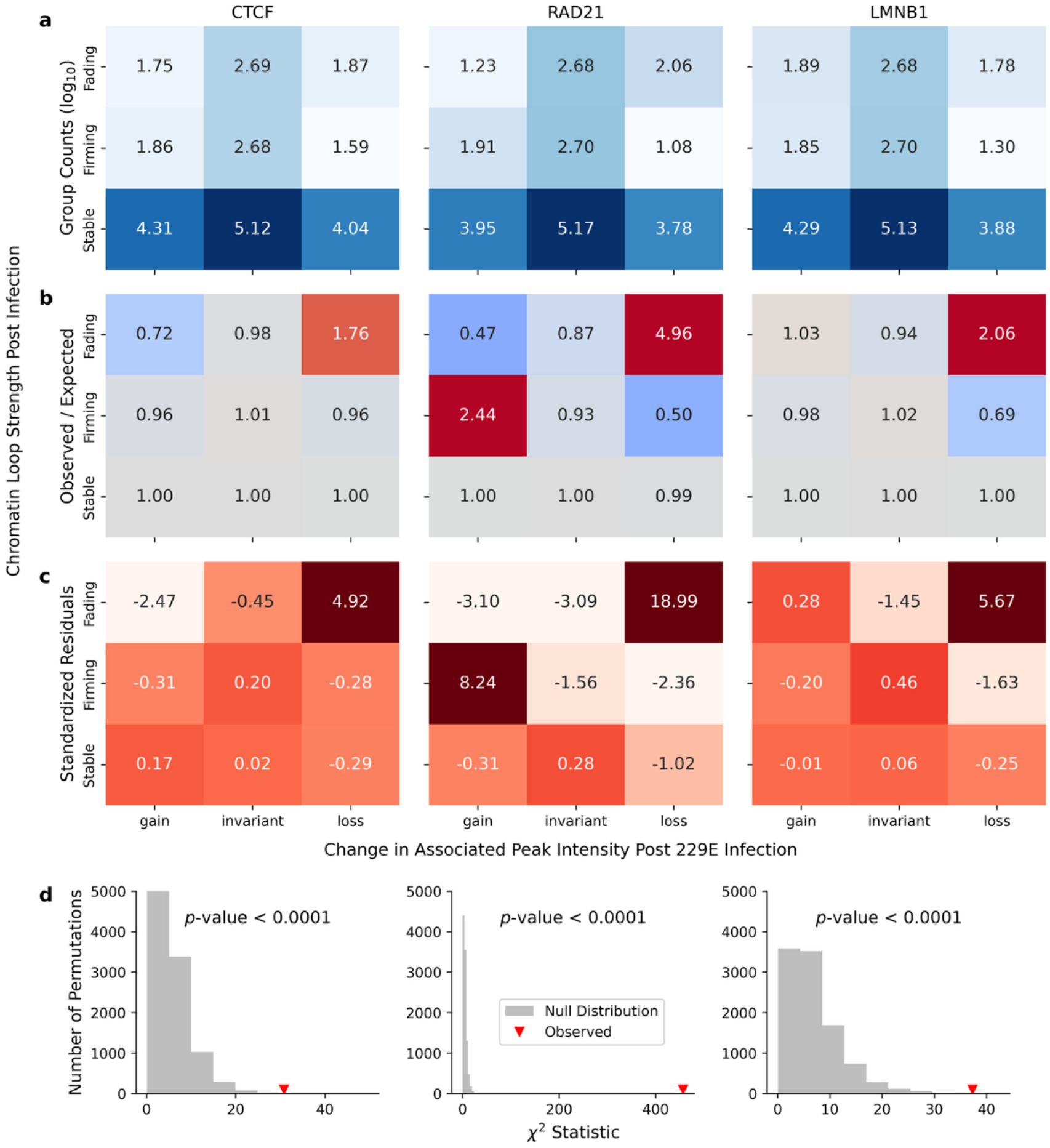
Independence between protein occupancy and chromatin loop strength. **a)** Within group counts (log_10_, white to blue colors) of categorized overlap between dynamic protein peaks of targeted structural proteins (x-axis) and changes in chromatin loop strength across 229E infection (y-axis). **b**) Blue to red color denote enrichment to depletion calculated as the observed overlap between change in nearest structural protein peak (x-axis) and the chang in chromatin loop strength (y-axis). **c**) The standardized residuals of each cell in rows above. Values greater or less than 2 and -2 respectively represent significant deviations away from expectation. Columns left to right show the non-independence between changes in peak occupancy and chromatin loop dynamics (post 229E infection) for CTCF, RAD21, and LMNB1 peaks. **d**) Null distributions generated from 10,000 permuted tests (circular permutations per chromosome) of independence (χ^2^ statistic) between changes in chromatin loop strength (y-axis) and protein occupancy changes (x-axis) for CTCF, RAD21, and LMNB1 peaks (left to right, respectively). Red triangles mark the observed χ^2^ quantifying non-independence between loop strength and protein occupancy.

**Sup. Figure 12:**
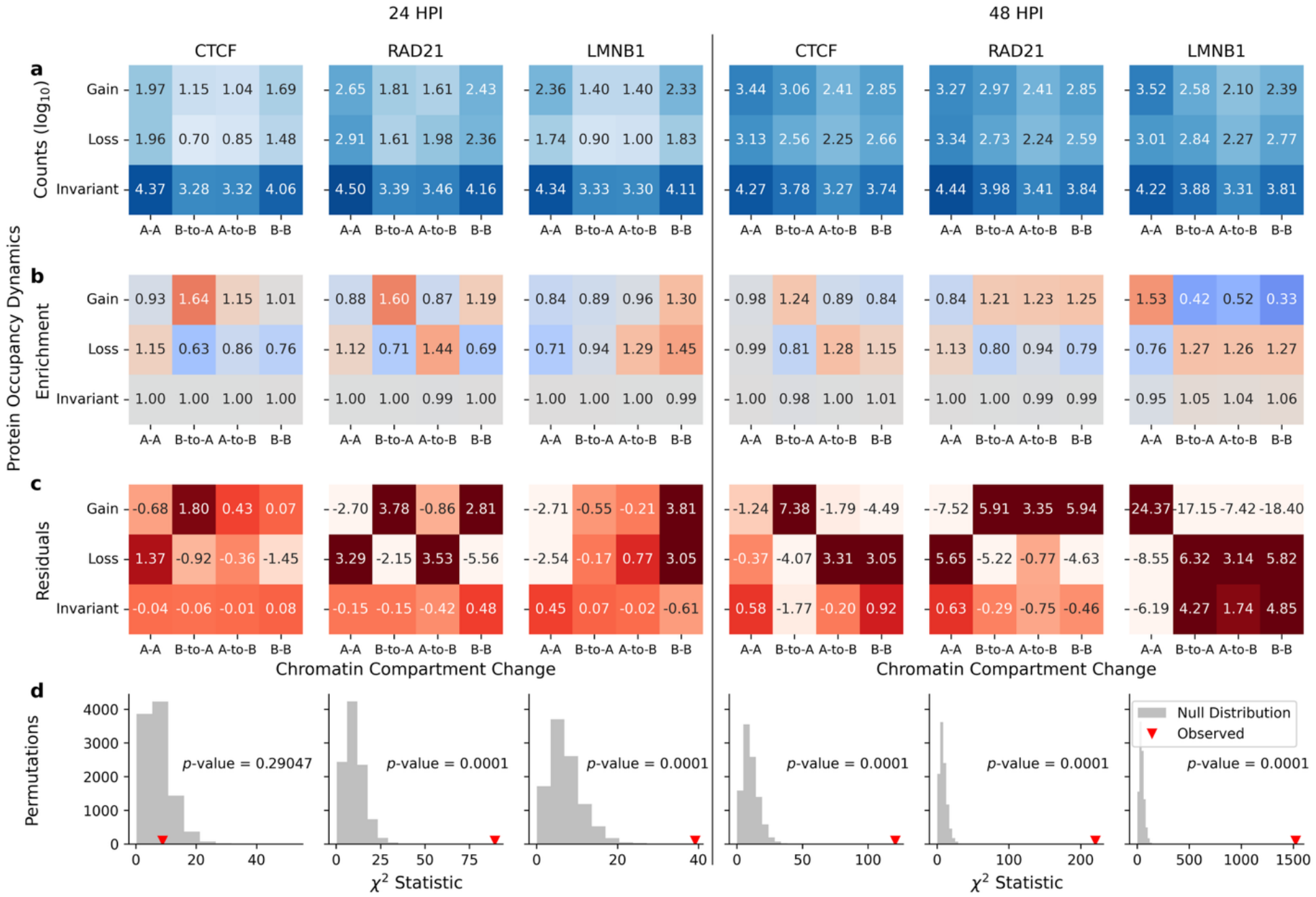
Testing of independence between changes in protein occupancy and chromatin compartment assignments post viral challenge. **a**) White to blue colors depict increasing, within group counts (log_10_ scale) of each type of observed overlap between reproducible shifts in chromatin compartments state (x-axis) and peak occupancy dynamics of assayed structural proteins (y-axis), CTCF, RAD21, and LMNB1, left to right columns respectively at 24 and 48 HPI (left and right panels, respectively). **b**) Red to blue colors denote enrichment to depletion calculated as the observed overlap divided by the expected overlap between chromatin compartment shifts (x-axis) and change in overlapping protein occupancy (y-axis) post infection. **c**) The standardized residuals (white to dark red colors) of each cell in rows above. Values greater or less than 2 and -2 respectively represent significant deviations away from expectation. Columns left to right show the non-independence between changes in chromatin compartment state (x-axis) and in peak occupancy (post 229E infection, y-axis) for CTCF, RAD21, and LMNB1 respectively, a black horizontal line separates testing at 24 and 48 HPI, left and right respectively. **d**) Null distributions (grey) of the independence statistic (χ^2^ x-axis), generated from 10,000 chromosome based, circular permutations of compartment state change (y-axis). Red triangles denote the observed χ^2^ statistic quantifying non-independence in chromatin compartment changes (x-axis) and structural protein changes, for the CTCF, RAD21, and LMNB1 proteins, left to right respectively at 24 and 48 HPI (left and right panels, respectively).

**Sup. Figure 13:**
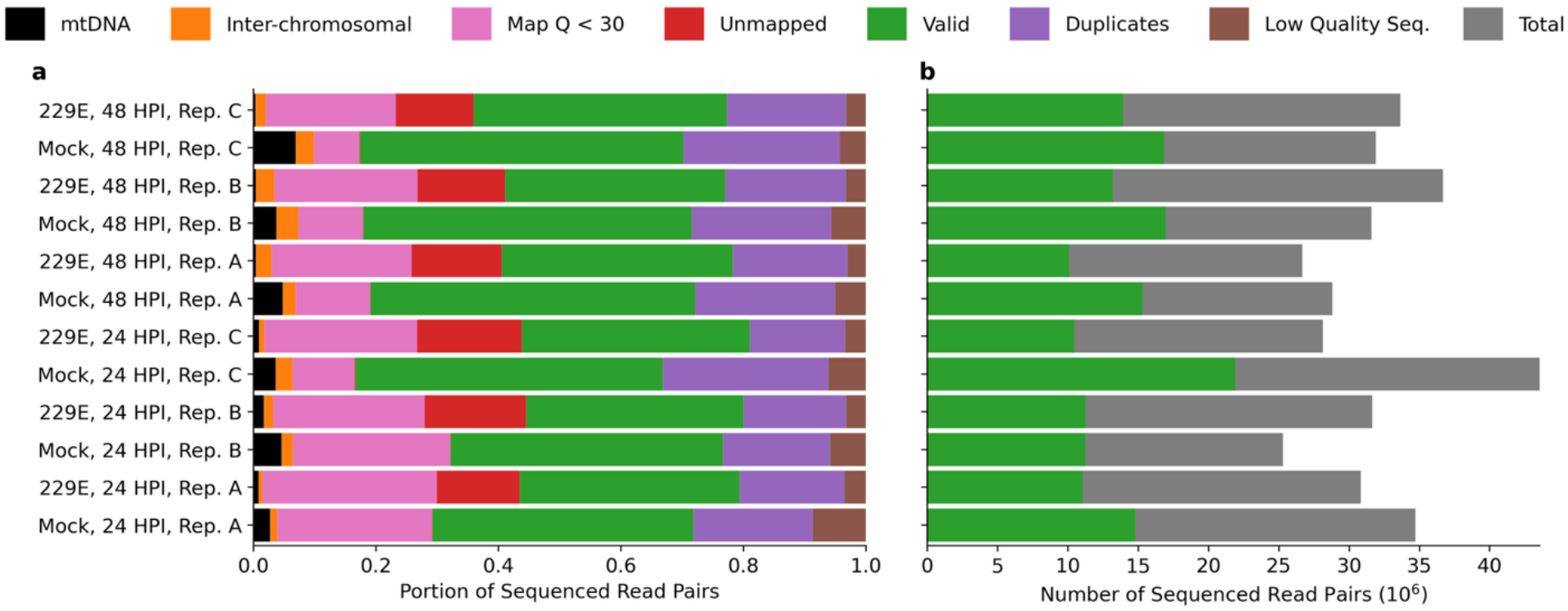
Mapping rates and patterns across RNA-seq samples. **a**) The mapping patterns (x-axis, colors) of paired-end reads across samples (y-axis). The 229E infected samples all have a significant number of paired-end reads going unmapped (shown in red) after aligning to the T2T reference genome. Subsequent analysis found that over 95% (on average across samples) of these reads map to the 229E viral sequence. **b**) The portion of valid (green) mapped paired reads compared to the total sequenced library (grey) across RNA-seq samples (y-axis). The x-axis denotes the total number of sequenced read pairs.

**Sup. Figure 14:**
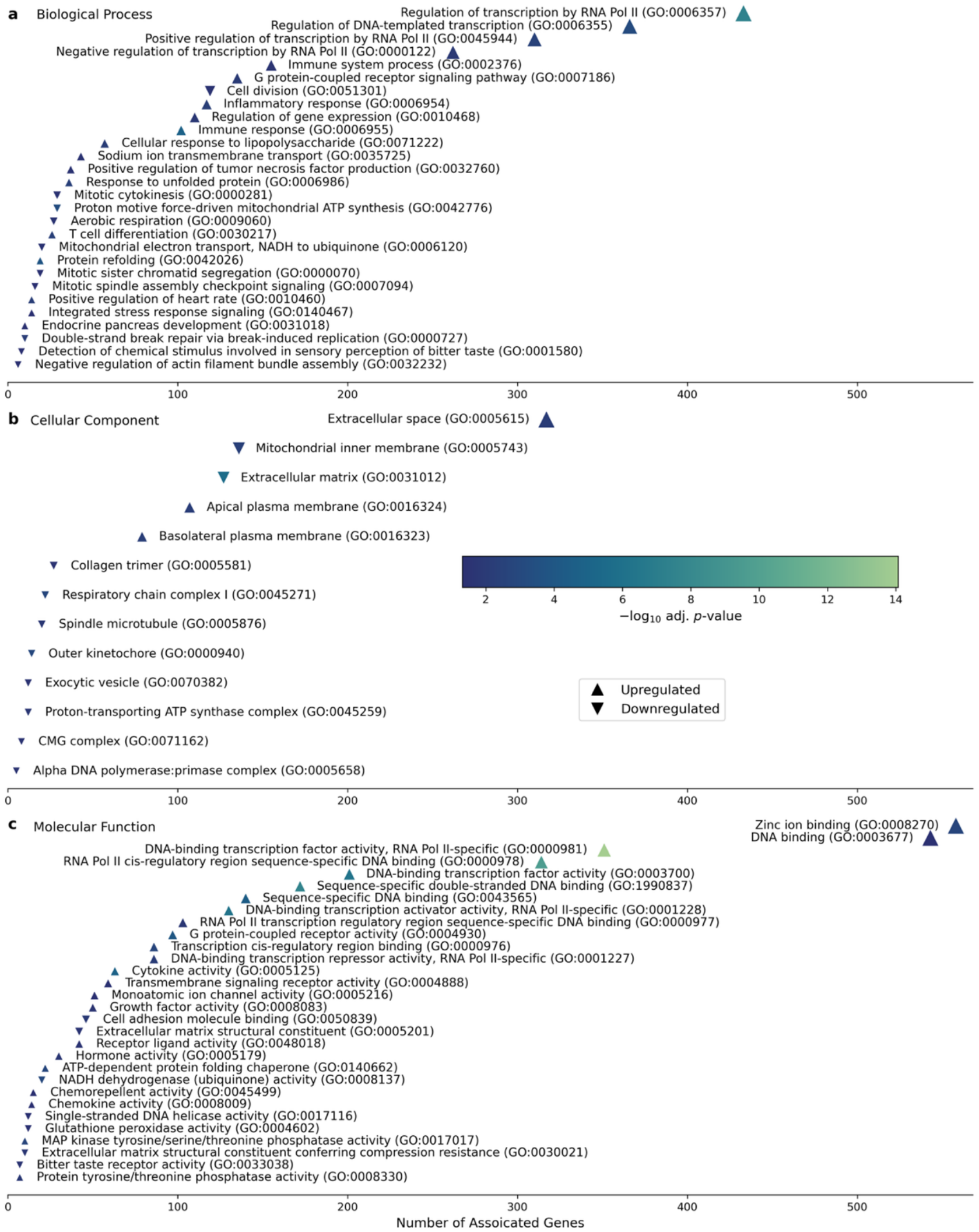
Gene ontology analysis of differential expressed genes. Using GOAT, the genes from RNA-seq analysis with significant up- and down-regulation were analyzed for enrichment/association with biological processes (**a**), molecular function (**b**), and cellular components (**c**). The position and size of triangles denote the number of associated genes (x-axis) and overall portion within the full set of differential expressed genes. The up or down direction and color of triangles indicate direction of the fold-change (log_2_) and overall magnitude of enrichment (respectively). The description and GO term of each biological processes, molecular function, and cellular component are annotated next to the number of associated genes.

**Sup. Figure 15:**
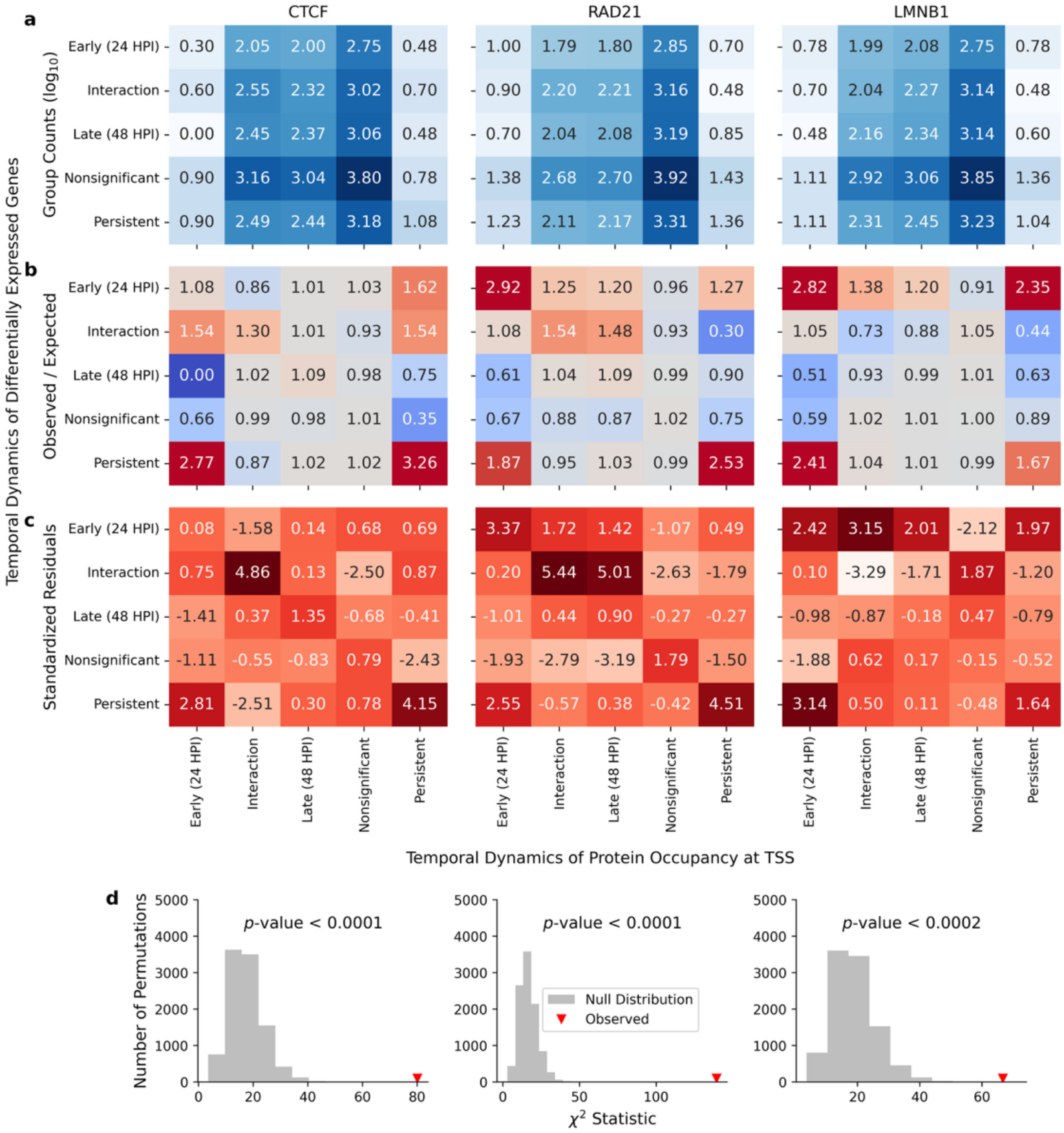
Independence of temporal gene expression and temporal protein occupancy at TSS across 229E infection. **a**) White to blue colors indicate increasing, within group counts (log_10_ scale) of each type of observed overlap between the temporal dynamic patterns of peaks assayed from structural proteins (x-axis) and temporal dynamics of differentially expressed genes (y-axis). **b**) Blue to red color denote enrichment to depletion calculated as the observed overlap count divided by the expected count in the temporal dynamic patterns of peaks assayed from structural proteins (x-axis) and temporal dynamics of differentially expressed genes (y-axis). **c**) The standardized residuals of each cell in rows above. Values greater or less than 2 and -2 respectively represent significant deviations away from expectation. Columns left to right show the non-independence between temporal changes in peak occupancy and gene expression for CTCF, RAD21, and LMNB1 post 229E infection. **d**) Null distributions (grey) of the independence statistic (χ^2^, x-axis), generated from 10,000 chromosome based circular permutations (y-axis). Red triangles denote the observed χ^2^ statistic quantifying non-independence in temporal gene expression and temporal protein occupancy at TSS, for the CTCF, RAD21, and LMNB1 proteins, left to right respectively.

**Sup. Figure 16:**
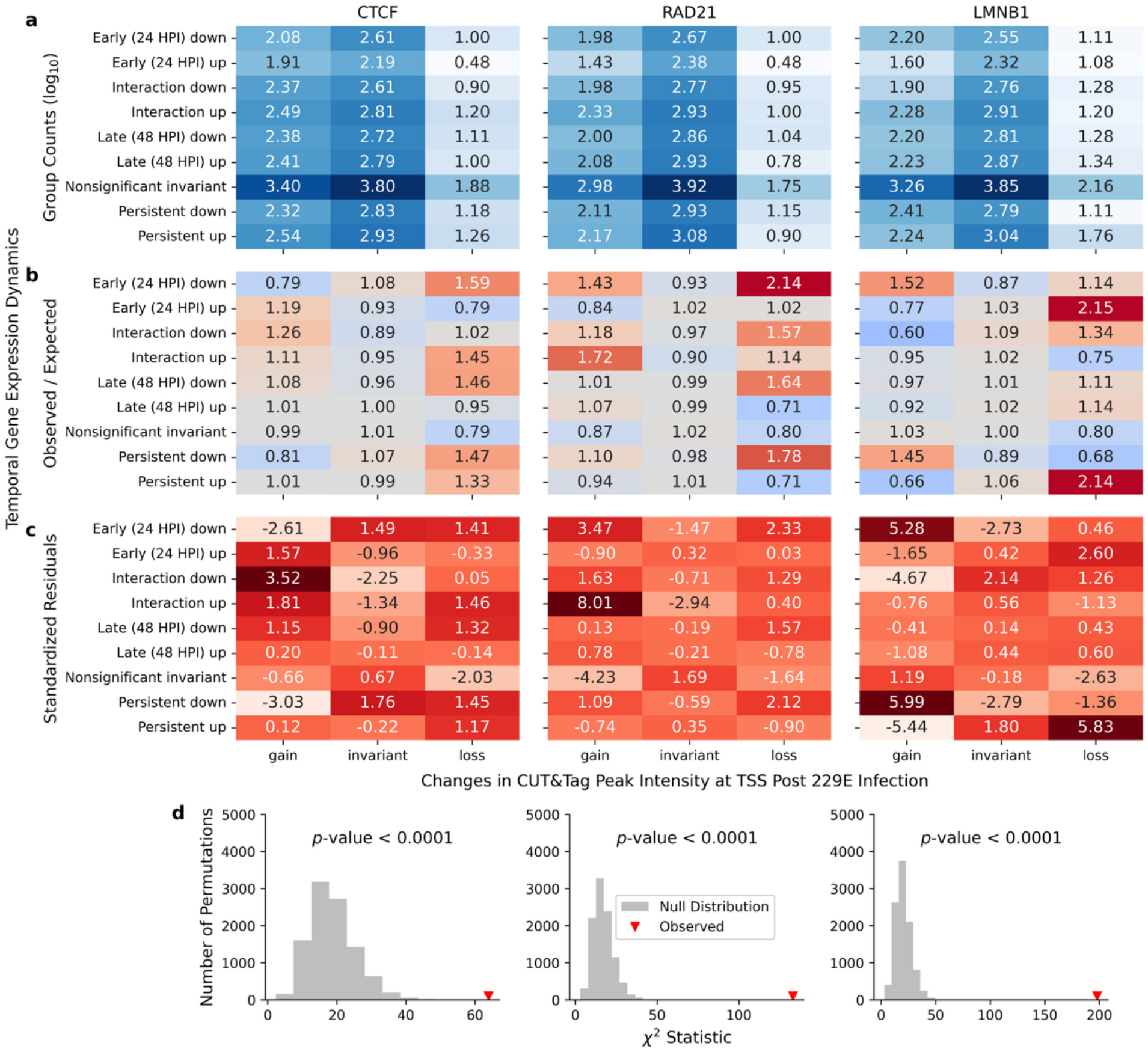
Independence in temporal gene expression dynamics and changes in protein occupancy at TSS. **a)** White to blue colors indicate increasing, within group counts (log_10_ scale) of each type of observed overlap between the directional shifts in CUT&Tag peak occupancy (x-axis) and spatial-temporal dynamic patterns of differentially expressed genes (y -axis). **b**) Blue to red color denote enrichment to depletion calculated as the observed overlap count divided by the expected count in the occupancy dynamic patterns of peaks assayed from structural proteins (x-axis) and the spatial-temporal dynamic patterns of differentially expressed genes (y-axis). **c**) The standardized residuals of each cell in rows above. Values greater or less than 2 and -2 respectively represent significant deviations away from expectation. Columns left to right show the non-independence between temporal changes in peak occupancy and gene expression changes for CTCF, RAD21, and LMNB1 post 229E infection. **d**) Null distributions (grey) of the independence statistic (χ^2^, x-axis), generated from 10,000 chromosome based circular permutations (y-axis). Red triangles denote the observed χ^2^ statistics quantifying non-independence in directional shifts in CUT&Tag peak occupancy and spatial-temporal dynamic patterns of differentially expressed genes, for the CTCF, RAD21, and LMNB1 proteins, left to right respectively.

**Sup. Figure 17:**
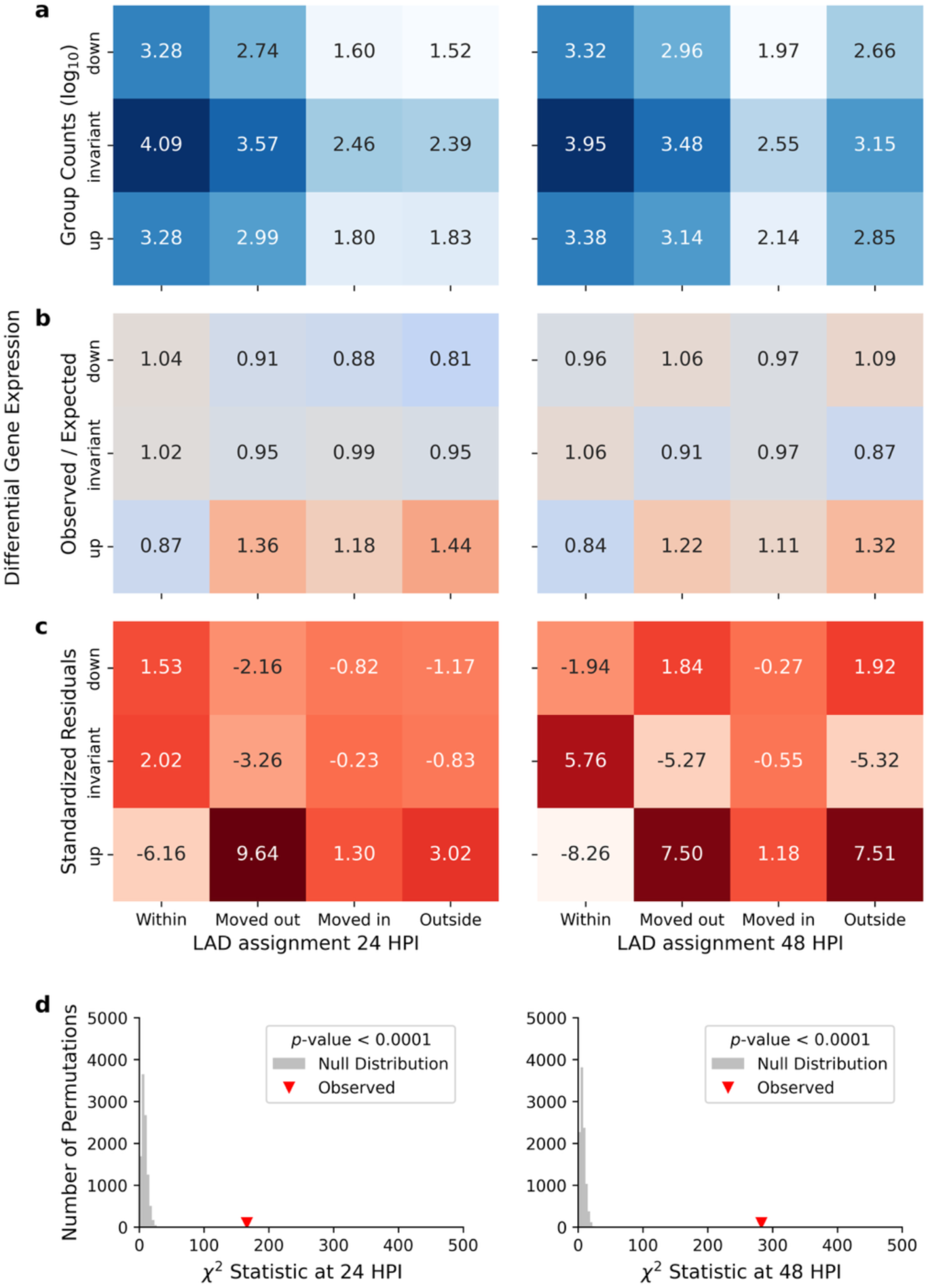
Independence between chromatin LAD assignment and gene expression. **a**) White to blue colors depict increasing, within group counts (log_10_ scale) of each type of observed overlap between the directional shifts in LAD assignments across genes (x-axis) and directional patterns of differentially expressed genes (y-axis) at 24 and 48 HPI (left and right, respectively). **b**) Blue to red color denote enrichment to depletion calculated as the observed overlap count divided by the expected count in the in shifts in LAD assignments (x-axis) and directional patterns of differentially expressed genes (y-axis). **c**) The standardized residuals of each cell in rows above. Values greater or less than 2 and -2 respectively represent significant deviations away from expectation. **d**) Null distribution (grey) of the independence statistic (χ^2^, x-axis), generated from 10,000 chromosome based circular permutations (y-axis). A red triangle denotes the observed χ^2^ statistics quantifying non-independence in dynamic patterns of differentially expressed genes and changing LAD assignment across genes at 24 and 48 HPI (left and right, respectively).

**Sup. Figure 18:**
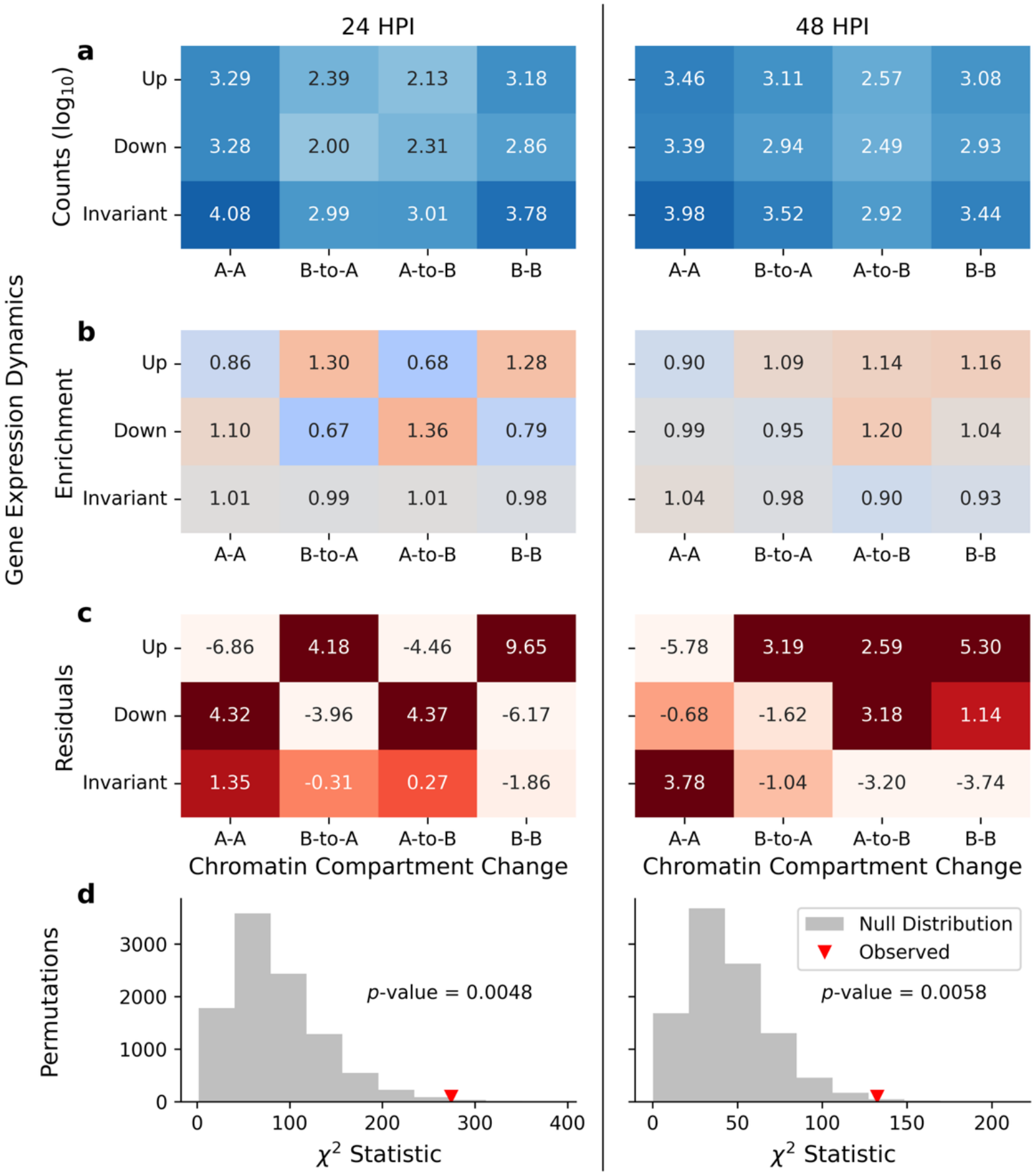
Independence between gene regulation changes and chromatin compartment shifts across 229E infection. **a**) White to blue colors display the increasing, within group counts (log_10_ scale) of each type of observed overlap between the directional shifts in chromatin compartment across 229E infection (x-axis) and directional patterns of differentially expressed genes (y-axis) at 24 and 48 HPI (left and right, respectively). **b**) Blue to red color denote enrichment to depletion calculated as the observed overlap count divided by the expected count between chromatin compartment transitions (x-axis) and directional patterns of differentially expressed genes (y-axis) at 24 and 48 HPI (left and right, respectively). **c**) The standardized residuals of each cell in rows above. Values greater or less than 2 and -2 respectively represent significant deviations away from expectation. **d**) Null distributions (grey) of the independence statistic (χ^2^, x-axis), generated from 10,000 chromosome based circular permutations (y-axis). A red triangle denotes the observed χ^2^ statistics quantifying non-independence in dynamic patterns of differentially expressed genes and changing chromatin compartment assignments at 24 and 48 HPI (left and right, respectively).

**Sup. Figure 19:**
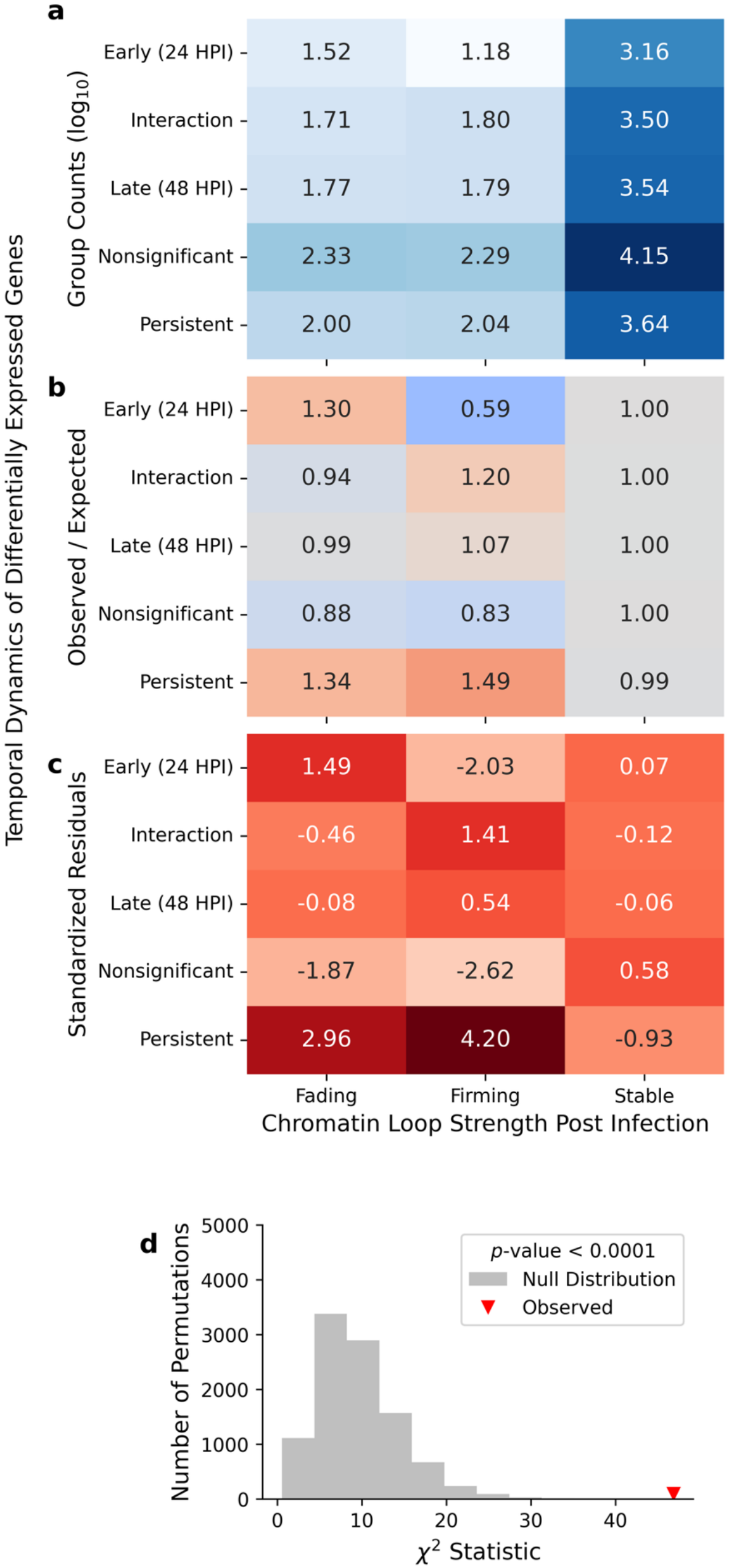
Independence of temporal gene expression and changing chromatin loop strength post 229E infection. **a**) White to blue colors indicate increasing, within group counts (log_10_ scale)of each type of observed overlap between changing chromatin loop strength (x-axis) and temporal dynamics of differentially expressed genes (y-axis). **b**) Blue to red color denote enrichment to depletion calculated as the observed overlap count divided by the expected count changing chromatin loops (x-axis) and temporal dynamics of differentially expressed genes (y-axis). **c**) The standardized residuals of each cell in rows above. Values greater or less than 2 and -2 respectively represent significant deviations away from expectation. **d**) Null distributions (grey) of the independence statistic (χ^2^, x-axis), generated from 10,000 circular permutations across chromosomes (y-axis). A red triangle denotes the observed χ^2^ statistic quantifying non-independence in temporal gene expression and changing chromatin loop strength.

**Sup. Figure 20:**
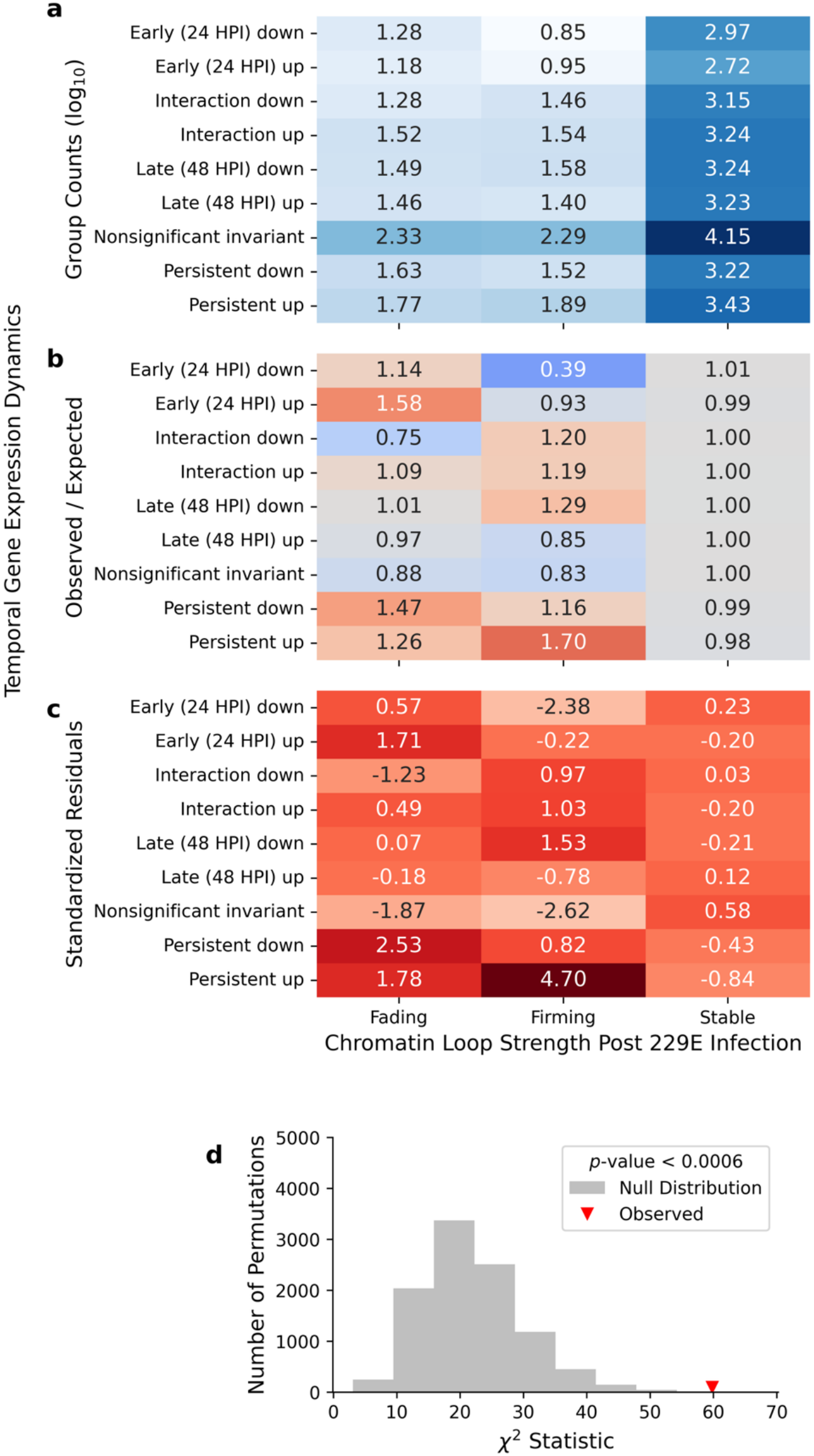
Independence of temporal gene expression dynamics and changing chromatin loop strength post 229E infection. **a**) White to blue colors indicate increasing, within group counts (log_10_ scale) of each type of observed overlap between changing chromatin loops (x-axis) and temporal gene expression dynamics of differentially expressed genes (y-axis). **b**) Blue to red color denote enrichment to depletion calculated as the observed overlap count divided by the expected count in changing chromatin loops (x-axis) and temporal gene expression dynamics of differentially expressed genes (y-axis). **c**) The standardized residuals of each cell in rows above. Values greater or less than 2 and -2 respectively represent significant deviations away from expectation. **d**) Null distributions (grey) of the independence statistic (χ^2^, x-axis), generated from 10,000 circular permutations across chromosomes (y-axis). A red triangle denotes the observed χ^2^ statistic quantifying non-independence in temporal gene expression and changing chromatin loop strength.

## Supplementary Material: Tables

**Sup. Table 1:** Mean (across replicates) fraction of reads in peaks (FRiP) and peak counts across assayed proteins and infection time course.

| **Protein** | **HPI** | **Infection** | **FRiP** | **Peak Counts** |
|---|---|---|---|---|
| CTCF | 24 | 229E | 0.41 | 37162 |
| CTCF | 24 | Mock | 0.61 | 47917 |
| CTCF | 48 | 229E | 0.15 | 22514 |
| CTCF | 48 | Mock | 0.51 | 45416 |
| LMNB1 | 24 | 229E | 0.18 | 28980 |
| LMNB1 | 24 | Mock | 0.34 | 52498 |
| LMNB1 | 48 | 229E | 0.14 | 21383 |
| LMNB1 | 48 | Mock | 0.27 | 36920 |
| RAD21 | 24 | 229E | 0.42 | 49196 |
| RAD21 | 24 | Mock | 0.53 | 53627 |
| RAD21 | 48 | 229E | 0.28 | 36354 |
| RAD21 | 48 | Mock | 0.59 | 58091 |

**Sup. Table 2:** Overlap between annotated genomic features (left column) and peaks from assayed structural proteins (last three columns).

| **Feature** | **CTCF** | **RAD21** | **LMNB1** |
|---|---|---|---|
| TSS | 16,592 | 18,091 | 17,318 |
| Intronic | 14,663 | 22,928 | 15,463 |
| Intergenic | 9,400 | 13,719 | 8,828 |
| Exonic | 5,241 | 6,355 | 4,447 |
| TES | 494 | 524 | 289 |

